# Microtubule lattice conformation promotes molecular and morphological neuron polarization

**DOI:** 10.64898/2026.12.15.773725

**Authors:** Jeremy R. Brown, Santiago P. Fregoso, Santos J. Franco, Jeffrey K. Moore

**Affiliations:** Department of Cell and Developmental Biology, University of Colorado Anschutz Medical Campus; Department of Pediatrics, University of Colorado Anschutz Medical Campus

## Abstract

Conformational changes in αβ-tubulin subunits that expand, compact, and twist the microtubule lattice have recently emerged as a mechanism for regulating the binding of microtubule associated proteins (MAPs). In this study we investigate the role of tubulin conformation in the microtubule lattice in the context of neuron polarization, using primary rat neurons in culture and newly formed neurons in the developing mouse brain. We test the hypothesis that the expanded lattice conformation promotes the formation of the axonal microtubule network by recruiting axon enriched MAPs and tubulin posttranslational modifications (PTMs). In primary neurons, we find that increasing the abundance of expanded lattice with an α-tubulin mutant that is deficient for GTP-hydrolysis promotes polarized neurite extension and recruitment of Kinesin-1 to the nascent axon. These changes are accompanied by an increase in levels of MAP2, which we show normally works to limit premature axon extension. In the developing mouse brain, increasing the abundance of expanded lattice with the α-tubulin mutant disrupts radial neuronal migration and axon extension across the corpus callosum, potentially through a premature initiation of axonogenesis. Our findings demonstrate that microtubule lattice conformation promotes intrinsic cytoskeletal polarization, accelerates axonogenesis in neurons, and suggests that under physiological conditions neurons may regulate lattice conformations to properly respond to extracellular signals. We propose a mechanism for intrinsic neuron polarization involving positive feedback between lattice expansion, Kinesin-1, and tubulin PTMs coupled to negative feedback by MAP2 that limits the effects of expanded microtubule lattice.

## INTRODUCTION

Microtubule networks are not simply structural, they act as platforms for modifications that store and convey molecular information. One form of information is the covalent modification of αβ-tubulin heterodimers with an array of PTMs. These include the addition and removal of an acetyl group at lysine 40 of α-tubulin, known as acetylation/deacetylation, and the removal and replacement of tyrosine at the carboxy-terminus of α-tubulin, known as detyrosination/tyrosination. These PTMs may be added or removed by enzymes that bind directly to tubulin in microtubules, or to soluble αβ-tubulin heterodimers in the cytosol, and alter interactions between αβ-tubulin heterodimers in the microtubule lattice or interactions with MAPs at the microtubule surface (Akella 2010, Shida 2010, Portran 2017, Eshun-Wilson 2019, Tapalidou 2012, Murofushi 1980, Nieuwenhuis 2017, Aillaud 2017, Peris 2006, McKenney 2016, Hotta 2022, Girão 2024). The ‘tubulin code hypothesis’ posits that αβ-tubulin PTMs constitute programs that guide the organization of microtubule networks for cell-type specific contexts (McKenna 2023, Verhey and Gaertig 2007).

A second form of information is conveyed by the conformational state of the microtubule lattice. High-resolution structural studies of microtubules assembled from purified αβ-tubulin heterodimers demonstrate that lattices can adopt distinct conformational states that are determined by assembly conditions and by the binding of MAPs. Lattices in microtubules assembled in the presence of non-hydrolyzable GTP analogs or using mutant αβ-tubulin that lacks hydrolysis activity exhibit longer axial lengths and are described as ‘expanded’, compared to lattices where GTP is hydrolyzed during assembly and are referred to as ‘compacted’ (Alushin 2014, Moores 2006, Estevez-Gallego 2020, Estevez-Gallego 2025). Inhibiting GTP hydrolysis also creates ‘twisted’ lattices where protofilaments exhibit low-angle deviation from the long axis of the microtubule, compared to straight lattices formed after GTP hydrolysis. These results establish that the nucleotide-binding state of αβ-tubulin determines the conformational state of the microtubule lattice. Studies of pre-assembled microtubules indicate that certain MAPs bind and stabilize specific lattice conformations. MAPs including Kinesin-1, MAP7, CAMSAP2/3, and TPX2 bind tighter to microtubules with expanded lattices, and at high concentrations create expanded lattices in microtubules made of tubulin in the GDP-bound state (Peet 2018, Ferro 2022, Siahaan 2022, Yue 2023, Paquette 2025, Yue 2026). Conversely, MAPs including MAP2, Tau, Dcx, and GEF-H1 bind tighter to and stabilize compacted lattices, and at high concentrations can create compacted lattices in microtubules made of tubulin in the GTP-bound state (Ettinger 2016, Siahaan 2022, Paquette 2025, Agulto 2025, Choi 2026, Meiring 2026). Collectively, these findings support a model where αβ-tubulin conformation and MAP binding synergize to create stable patterns for MAP recruitment to, or eviction from, microtubule lattices.

Current evidence for the existence of distinct lattice conformational states relies heavily on in vitro reconstitution studies using purified proteins, which do not replicate the complexity of microtubule networks in cells. A cryo-electron tomography study of microtubule lattices in human osteosarcoma cells shows that approximately 25% of lattices, excluding the microtubule ends, include regions of expanded conformation while the remainder exhibit the compacted conformation, and that a rigor mutant form of Kinesin-1 selectively localizes to the expanded lattices (de Jager 2024). More recent cryo-electron tomography work shows that axon-like extensions formed by neurons derived from human induced pluripotent stem (iPS) cells are enriched for expanded lattices, while undifferentiated iPS cells exhibit predominantly compacted lattices (Zehr 2026). This suggests that gene regulatory networks that drive cell differentiation may dictate the relative abundance and positioning of microtubule lattice conformations.

Neurons of the rodent cerebral cortex are an excellent model for examining these ideas. Cortical neurons polarize to form axonal and somatodendritic compartments that are essential for physiological roles in transmitting bioelectrical signals across the brain. In vivo, cortical neuron polarization is coordinated by extrinsic cues released by both cells in the nearby developing brain and target tissues in distant regions. These cues converge upon the actin and microtubule cytoskeleton to drive the dynamics of neurites and eventual formation of axon and dendrites (Schelski and Bradke 2017, Yogev and Shen 2017). Most newly born cortical neurons, especially in mid-to-late cortical development, visit a multipolar stage where they extend multiple neurites that undergo dynamic extension and retraction events. These neurites respond to local signals that promote transition from the multipolar stage to a bipolar morphology as they migrate radially to their final destinations in the cortical plate (Dent 2011). During migration they extend and stabilize the trailing neurite as the axon, a process known as axonogenesis. Extracellular cues then promote further extension and steering of the axon toward distant target cells in the brain (Noctor 2004). Although guided by extracellular cues in vivo, polarization is an intrinsic property of neurons and can be recapitulated by isolated neurons in a stereotypic series of events (Dotti 1988). First, the isolated neuron depolarizes to adopt an immature state that is morphologically characterized by a radially symmetric lamellipodia. After approximately 1 day in vitro (DIV1) neurons enter a multipolar phase by extending and retracting multiple, short neurites through the assembly and disassembly of actin and microtubule networks (Baas 1993, Bradke and Dotti 1999, Bradke and Dotti 2000, Witte 2008). At approximately DIV2, one neurite switches to a relatively more persistent extension and becomes longer than all others, reaching lengths >60 µm (Dotti 1988). At this point the longest neurite is committed to become the axon. Morphological polarization of neurons in vitro is accompanied by molecular polarization of the microtubule cytoskeleton. The switch to persistent extension is immediately preceded by the enrichment of Kinesin-1 activity in the nascent axon (Jacobsen 2006). By DIV21, dephosphorylated Tau becomes enriched along microtubules in the nascent axon while MAP2 becomes enriched in the soma and all other neurites except the axon (Bloom and Vallee 1983). Microtubules in the axonal compartment also become enriched for acetylation and detyrosination PTMs (Hammond 2010). Detyrosination is required for neuronal polarization and subsequent axon formation (Konishi and Setou 2009, Aillaud 2017). In contrast, acetylation is not required for polarization or axon formation, but promotes axonal transport in mature neurons (Dompierre 2007, d’Ydewalle 2011, Li 2012, Godena 2014). Using this body of knowledge as a model, we sought to understand how microtubule lattice conformation contributes to remodeling microtubule networks during the process of neuron polarization.

In this study, we investigate the roles of lattice conformation in polarizing neurons in culture and in the developing mouse brain. We alter lattice conformation by using an α-tubulin mutant that disrupts the catalytic glutamate at position 254, which normally contacts γ-phosphate of GTP (Lowe 2001). Previous studies in budding yeast and with recombinant human tubulin show that replacing this glutamate with alanine (E254A) creates stable microtubules that do not hydrolyze GTP and exhibit constitutively expanded lattices with a negative twist (Anders and Botstein, 2001; Roostalu 2020; Lafrance 2022). Our results demonstrate that increasing the abundance and persistence of the expanded lattice conformation accelerates nascent axon extension and the recruitment of Kinesin-1 to the nascent axon. We also show that MAP2 protein levels increase in response to lattice expansion, suggesting a homeostatic mechanism to counteract the accumulation of the expanded lattice in neurons. Finally, our results in mouse brain development show that increasing abundance of expanded lattice disrupts polarization dependent neuronal migration and axon extension across the midline as part of the corpus callosum, indicating that neurons in vivo must retain the ability to nimbly transition between lattice states to properly respond to extracellular guidance cues.

## RESULTS

### Tubulin GTP-hydrolysis mutant alters microtubule lattice conformation in primary rat neurons

We predicted that an ectopically expressed GTPase-deficient α-tubulin mutant, TUBA1A-E254A (Figure 1A), might act dominantly in neurons by assembling into microtubules and inhibiting the lattice compaction that normally accompanies GTP hydrolysis. We tested our prediction by transfecting primary rat neurons with a plasmid that co-expresses the mutant *TUBA1A*-E254A and transfection marker GFP to identify transfected cells. As a control we transfected neurons with a plasmid that co-expresses wild-type *TUBA1A* and transfection marker GFP. We chose to manipulate the *TUBA1A* isotype because it is the most prevalent α-tubulin in post-mitotic neurons and was previously used to create hydrolysis deficient tubulin (Surrey 2020). We designed both mutant and control *TUBA1A* alleles to include a 6xHistidine (6xHis) insertion after the 43^rd^ amino acid in α-tubulin, which projects into the microtubule lumen and enables the detection of the ectopically expressed α-tubulin by immunocytochemistry without altering function (Buscaglia 2021). We transfected these expression plasmids into freshly dissociated neurons from the cortices of P0-1 rat pups. After one day in vitro (DIV1), ectopic TUBA1A and TUBA1A-E254A protein is detected in transfected neurons by fixing cells and staining with an antibody to 6xHis (Figure S1A). To confirm assembly into microtubules, we extracted soluble proteins from neurons by briefly treating cells with detergent while retaining assembled microtubules by the addition of Taxol to the extraction buffer prior to fixation (see Materials and Methods). Both TUBA1A-WT and TUBA1A-E254A proteins show assembly into microtubules in this experiment, and at similar levels based on measuring 6xHis signal (Figure 1B; S1A-B). As a control, we transfected cells with another mutant α-tubulin protein that exhibits a reduced ability to assemble into microtubules (TUBA1A-T349E; Hoff 2022). As expected, this mutant is expressed in cells but removed by the extraction of soluble proteins (Figure 1B). These results demonstrate that ectopically expressed α-tubulin assembles into neuronal microtubules after as little as one day in vitro.

**Figure 1:**
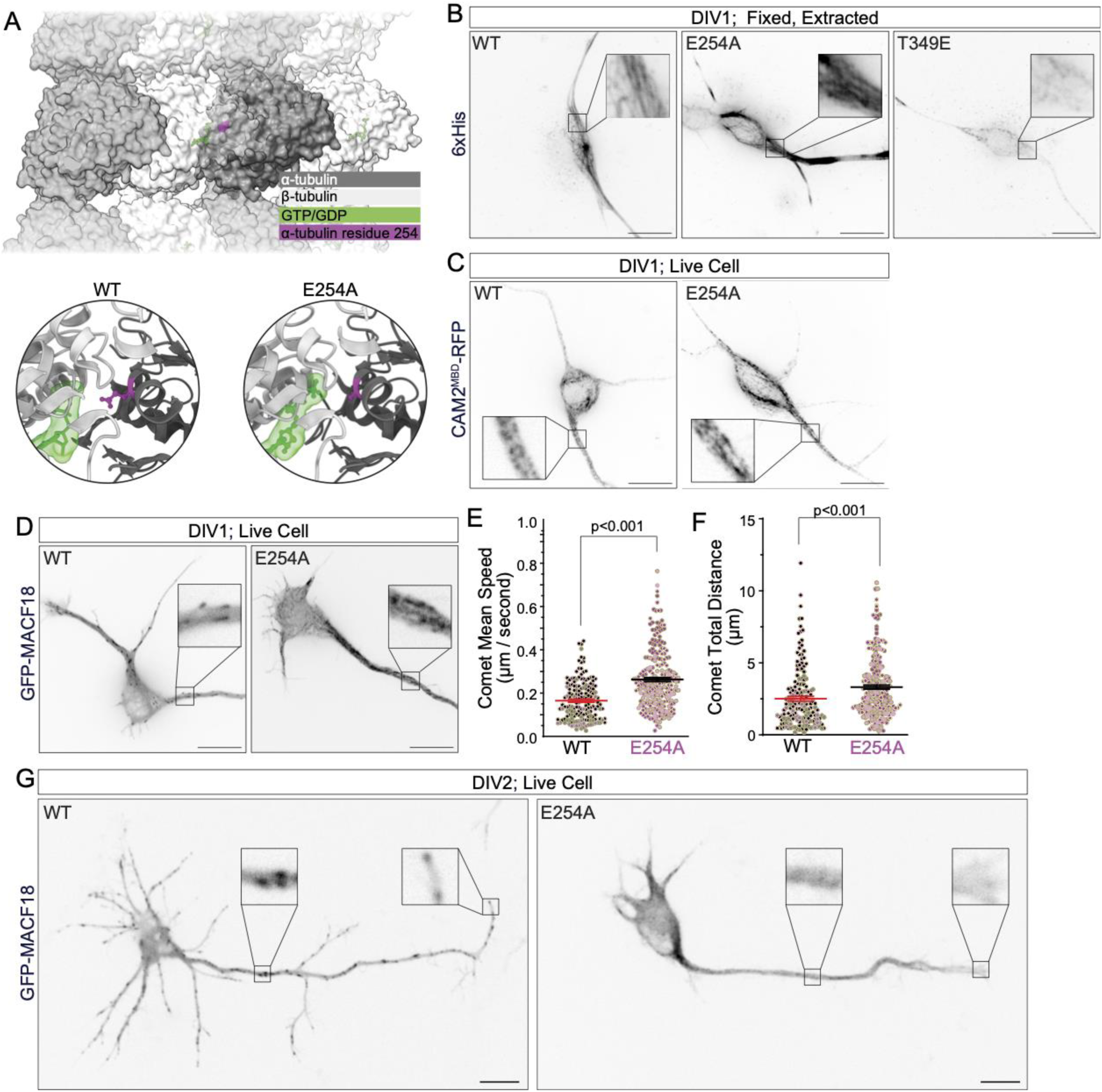
Ectopic expression of TUBA1A-E254A alters lattice conformation and microtubule dynamics in primary rat neurons. A) Model of microtubule lattice, with insets showing the catalytic GTPase pocket. Lower left inset is the pocket of a GDP microtubule lattice assembled from wildtype TUBA1A, pdb:3JAR. Bottom right inset is the pocket of a GTP microtubule lattice assembled from mutant TUBA1A-E254A, pdb: 7SJ9. B) Immunocytochemistry staining for 6xHis in DIV1 primary rat neurons expressing TUBA1A-WT, TUBA1A-E254A, or TUBA1A-T349E. ‘Extracted’ samples were pre-permeabilized with buffer containing detergent and Taxol to remove soluble protein while maintaining microtubules, prior to fixation and staining. All scale bars represent 10 microns. C) Super resolution imaging in living neurons of CAMSAP2^MBD^-RFP co-expressed with either TUBA1A-WT or TUBA1A-E254A. Insets depict a 4x digital zoom-in to regions of CAMSAP2^MBD^-RFP. D) Living neurons co-expressing GFP-MACF18 with either TUBA1A-WT or TUBA1A-E254A at DIV1. Insets depict a 4x digital zoom-in to comets in the region denoted by the box. E) Mean speed of GFP-MACF18 comets in neurons co-expressing either TUBA1A-WT or TUBA1A-E254A at DIV1. Data are from three biological replicates, indicated by the shading of data points. At least 6 cells were analyzed per biological replicate. Bars are mean values for all data points per condition, ± SEM. p-value determined by Student’s t-test. F) Mean distance traveled by GFP-MACF18 comets in neurons co-expressing either TUBA1A-WT or TUBA1A-E254A at DIV1. G) Living neurons co-expressing GFP-MACF18 with either TUBA1A-WT or TUBA1A-E254A at DIV2. Insets depict a 4x digital zoom-in to comets in the region denoted by the box.

To confirm that TUBA1A-E254A expression increases the abundance of expanded and twisted lattices, we examined the localization of proteins that selectively bind to these conformations. CAMSAP2 stabilizes the minus ends of microtubules through the combined activity of a Microtubule Binding Domain (MBD) that binds and stabilizes the expanded lattice conformation and a CKK domain that recognizes protofilament curvature near the minus end (Jiang 2014, Atherton 2019, Cao 2020, Yue 2023, Liu and Shima 2023). We examined the localization of a fluorescently tagged construct containing the CAMSAP2 MBD (CAM2-MBD-RFP). In control cells expressing TUBA1A-WT, CAM2-MBD-RFP exhibits punctate localization that is enriched in the soma, in both DIV1 (Figure 1C) and DIV2 neurons. However, in cells expressing E254A, CAM2-MBD-RFP exhibits a more filamentous localization pattern that is present in both the soma and also in neurites (Figure 1C). These results are consistent with TUBA1A-E254A expression increasing the abundance of regions of expanded lattice along neuronal microtubules.

EB proteins track the growing ends of microtubules by recognizing a GTP-hydrolysis transition state of the lattice that exhibits a negative twist (Zhang 2015, Zhang 2018, LaFrance 2022). On microtubules assembled from purified TUBA1A-E254A tubulin, EB3 decorates the entire lattice and exhibits ∼5X stronger binding compared to the transition state of wild type microtubule lattices (Roostalu 2020). This suggests that TUBA1A-E254A creates a persistent lattice state that resembles the transition state of the lattice normally found between the growing plus end and the GDP lattice of a microtubule. We therefore sought to examine EB protein localization in neurons expressing TUBA1A-E254A.

To avoid potential artifacts generated by increasing EB expression, we measured the localization of endogenous EB proteins by co-expressing TUBA1A-WT or TUBA1A-E254A with GFP-MACF18, a dimerized form of an 18 amino acid fragment containing the SxIP motif from MACF2. GFP-MACF18 binds to endogenous EB proteins thereby labeling EBs in living cells without altering EB expression levels or directly interacting with the microtubule (Cao 2020, Wood and Moore 2025). In control neurons expressing TUBA1A-WT, GFP-MACF18 exhibits comet-like foci that travel through neurites and the soma (Figure 1D; Video 1). We noticed that DIV1 neurons tend to exhibit longer GFP-MACF18 comets compared to DIV2 neurons, suggesting changes in either microtubule assembly rates, EB expression, or lattice conformations between DIV1 and DIV2 (Figure 1D and G; S1C and H). Neurons expressing TUBA1A-E254A exhibit two populations of GFP-MACF18, one that localizes to comets and another that localizes to long extensions (Figure 1D; S1D and I; Video 2). While both populations could be observed in the same cells, we find comets of GFP-MACF18 are most apparent in cells with lower levels of TUBA1A-E254A and GFP-MACF18 co-expression (Figure S1D and I).

Although GFP-MACF18 levels did vary from cell to cell, the distributions of signal intensities are similar between TUBA1A-WT expressing cells and TUBA1A-E254A expressing cells, and the signal was not significantly polarized to any neurite (Figure S1E-G). We compared the movement of GFP-MACF18 comets and found that in TUBA1A-E254A expressing cells comets travel faster and for longer distances than in control cells (Figure 1E-F). We interpret the increased velocity as faster microtubule assembly rates and the longer travel distances of comets as evidence of decreased catastrophe in TUBA1A-E254A expressing cells. These results are reminiscent of the faster assembly rates and decreased catastrophe frequencies seen for microtubules assembled in vitro from purified TUBA1A-E254A mutant tubulin (Roostalu 2020). Long extensions of GFP-MACF18 are more prominent in cells with higher levels of TUBA1A-E254A expression and these long extensions appear to accumulate near the base of neurites (Figure 1D and E; S1D and I). Localization of GFP-MACF18 to long extensions is consistent with EB decoration along microtubule lattices locked in the GTP-like conformation, instead of the normal localization to a small transition zone between the growing microtubule end and compacted GDP lattice. Together our CAM2-MBD-RFP and GFP-MACF18 results are consistent with ectopic expression of TUBA1A-E254A increasing the abundance of expanded and twisted microtubule lattices in neurons. Furthermore, these effects appear to increase with the level of TUBA1A-E254A expression.

### Microtubule lattice conformation is important for neuronal polarization in vitro

To test how increasing the abundance of expanded and twisted microtubule lattices impacts neuronal morphogenesis, we monitored the formation of neurites in transfected primary rat neurons for several days after plating. By DIV1, control neurons expressing TUBA1A-WT exhibit multiple neurites per cell (Figure 2A). Over the next two days, the number of neurites per cell slightly decreases, but the sum of neurite lengths per cell nearly doubles (Figure 2B-D). This change in neurite length is mostly due to the extension of one major neurite. By DIV2 this major neurite accounts for approximately half of the sum of all neurite lengths in the cell (Figure 2E and F). This is consistent with previous characterization of the morphogenesis of cultured rat hippocampal neurons, with the longest neurite in our experiments representing the morphological behavior of the nascent axon (Dotti 1988).

**Figure 2.**
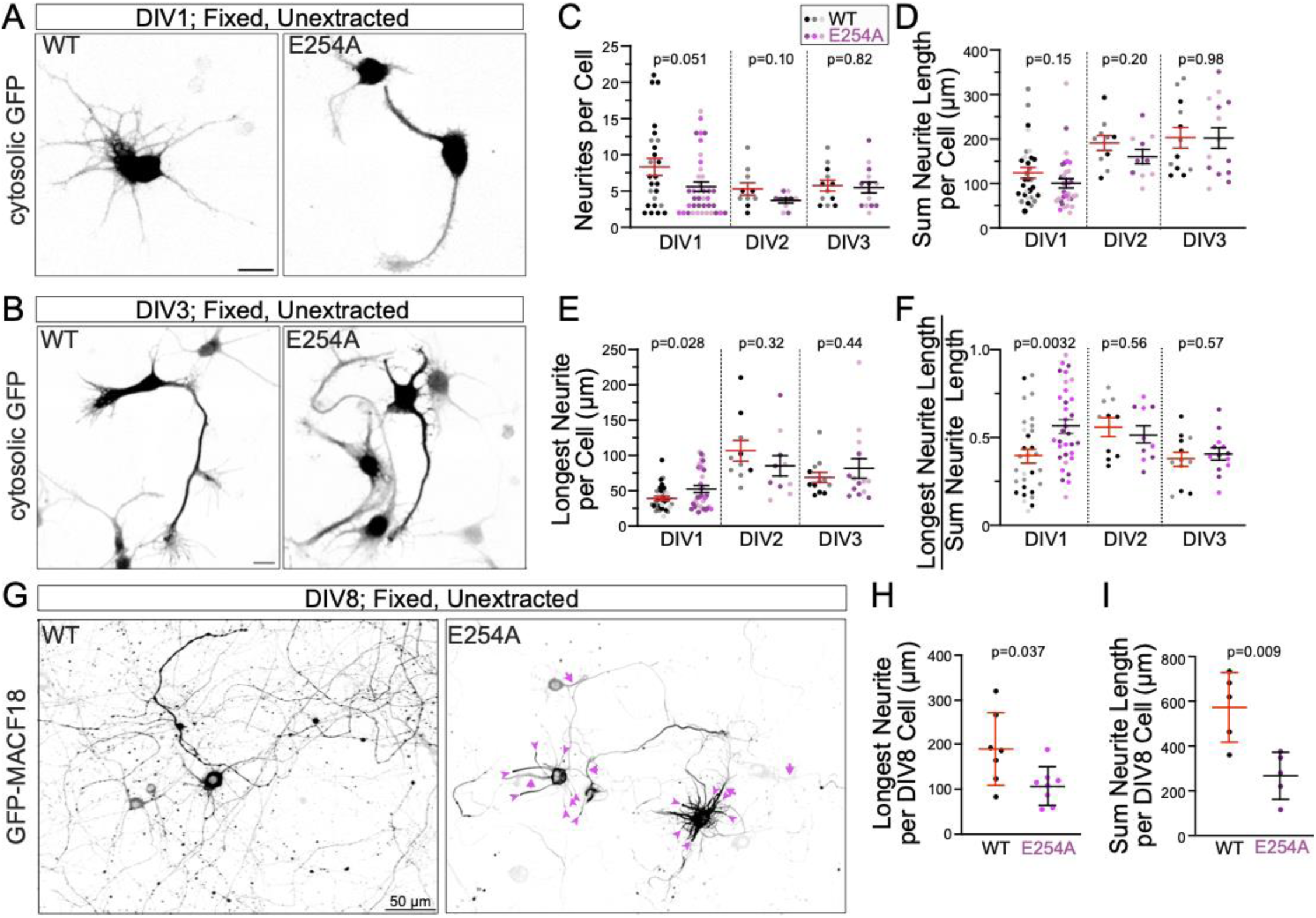
Ectopic expression of TUBA1A-E254A alters primary rat neuron morphogenesis. A) Unextracted, fixed neurons co-expressing cytoplasmic GFP with either TUBA1A-WT or TUBA1A-E254A at DIV1. All scale bars represent 10 microns B) Unextracted, fixed neurons co-expressing cytoplasmic GFP with either TUBA1A-WT or TUBA1A-E254A at DIV2. C) Number of neurites per cell at DIV1, 2 or 3. Colors indicate biological replicates. Bars are mean values for all data points at each DIV, ± SEM. p-value determined by Kolmogorov-Smirnov t-test. D) Sum of all neurite lengths per cell at DIV1, 2 or 3. P-value determined by Kolmogorov-Smirnov t-test. E) Length of longest neurite per cell at DIV1, 2 or 3. p-value determined by Kolmogorov-Smirnov t-test. F) Ratios of the longest neurite length to sum of neurite lengths per cell at DIV1. p-value determined by Kolmogorov-Smirnov t-test. G) Unextracted, fixed neurons co-expressing cytoplasmic GFP with either TUBA1A-WT or TUBA1A-E254A at DIV8. Arrows point to the longest neurite. Arrowheads point to the shorter neurites. H) Length of longest neurite per cell at DIV8. p-value determined by Kolmogorov-Smirnov t-test. I) Sum of all neurite lengths per cell at DIV8. P-value determined by Kolmogorov-Smirnov t-test.

Neurons expressing TUBA1A-E254A exhibit changes in the number and lengths of neurites. By DIV1, TUBA1A-E254A cells exhibit fewer neurites than control cells, with many cells exhibiting just 2 neurites (Figure 1A and C). However, the longest neurite in TUBA1A-E254A cells is significantly longer than control cells at DIV1 (Figure 2E; S2). Importantly, the sum of neurite lengths per cell is not significantly different between TUBA1A-E254A and control cells (Figure 2D). This suggests that TUBA1A-E254A expression does not alter total neurite extension per cell but accelerates the commitment to the longest neurite. By DIV2 and DIV3, these differences are no longer significant; neurite number and neurite lengths in TUBA1A-E254A cells are similar to control cells (Figure 2C-F). This suggests that ectopic expression of TUBA1A-E254A accelerates an early step in morphological neuron polarization.

To determine effects of aberrant lattice conformation on later stages of morphogenesis, we examined neuron morphology 8 days after transfection and plating. By DIV8, control neurons exhibit axons that are up to hundreds of microns long and branched, along with multiple long dendrites (Figure 2G). In contrast, neurons expressing TUBA1A-E254A exhibit axons and dendrites that are shorter with aberrant structures (Figure G-I). The longest neurite, presumably the axon, is often abnormally broad near its base at the soma (Figure 2G; arrows). The other neurites, presumably dendrites, are short and thick with blunt ends (Figure 2G, arrowheads). We conclude that increasing the abundance of expanded and twisted microtubule lattices accelerates neuronal polarization but disrupts the proper morphogenesis axons and dendrites.

### Microtubule lattice expansion and twist promotes microtubule acetylation

We next asked how lattice conformation impacts neuronal tubulin post-translational modifications (PTMs). We focused our experiments on DIV1, because this time point shows the strongest effects of TUBA1A-E254A expression on accelerating neuronal polarization (Figure 2). Previous studies show that tubulin acetylation and detyrosination increase in cells treated with Taxol, which expands the microtubule lattice (Jansen 2023, Yue 2023, Hotta 2026). We therefore predicted that TUBA1A-E254A expression might similarly promote tubulin acetylation and detyrosination. To measure tubulin acetylation, we performed immunocytochemistry on fixed neurons using an antibody that recognizes the acetylated lysine 40 of α-tubulin (Figure 3A). Since α-tubulin lysine 40 is selectively acetylated when tubulin is in the polymer state, we did not perform soluble protein extraction before fixing these samples. We find that cells expressing TUBA1A-E254A exhibit increased acetylation (Figure 3A). To quantitatively compare the amount of α-tubulin lysine 40 acetylation, we created masks outlining individual cells and measured the average signal intensity per cell then we subdivided the whole cell mask into neurite masks and compared signal intensities in individual neurites. We find that mean α-tubulin lysine 40 acetylation levels per cell are increased 2-fold in cells expressing TUBA1A-E254A, compared to control cells (Figure 3B; p < 0.0001). Furthermore, this acetylation increase is seen across all neurites in cells expressing TUBA1A-E254A and is not restricted to the longest neurite (Figure 3C-E).

**Figure 3.**
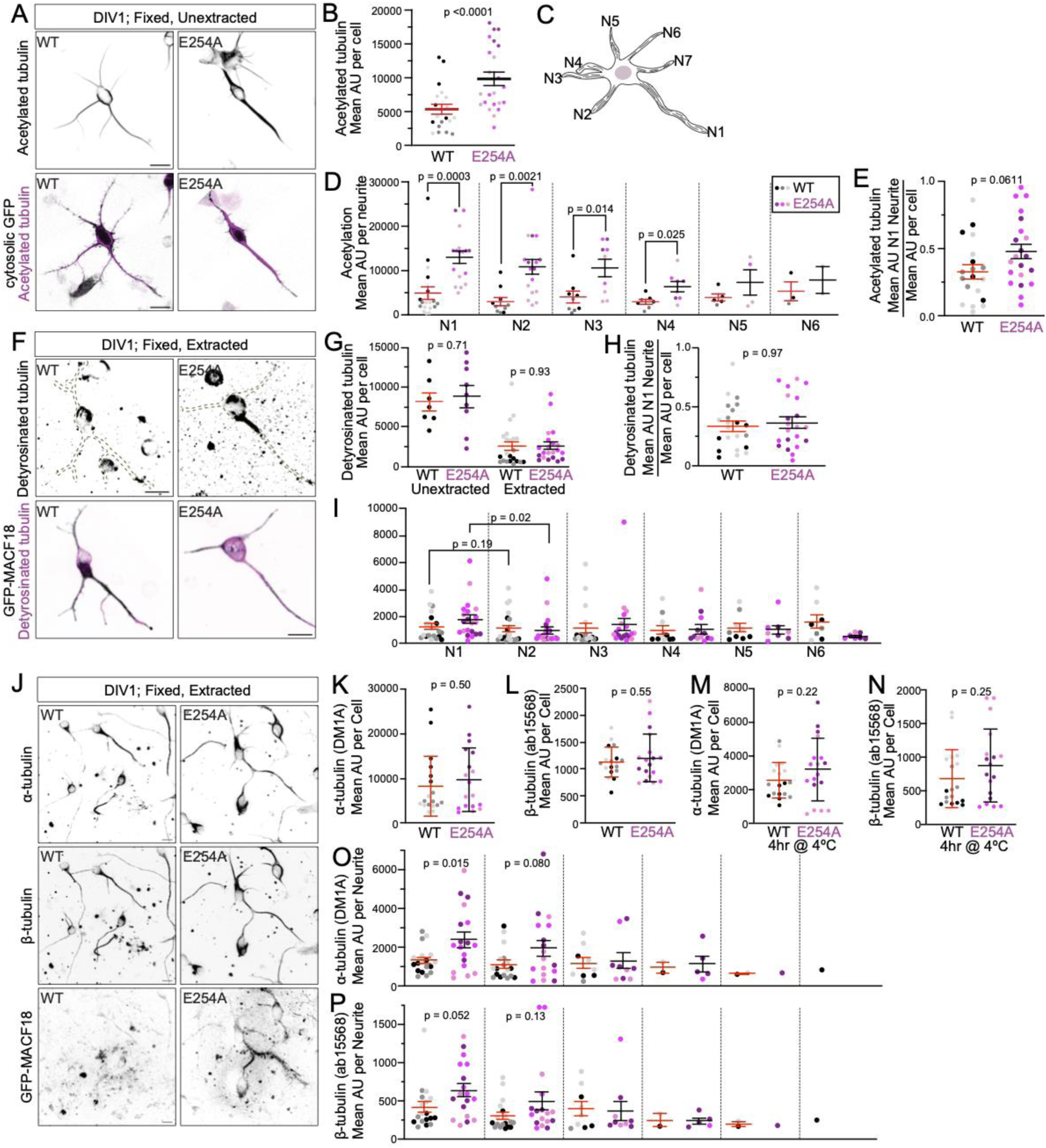
The abundance of tubulin PTMs in primary rat neurons is sensitive to expanded microtubule lattice conformations. A) Unextracted, fixed neurons co-expressing cytoplasmic GFP with either TUBA1A-WT or TUBA1A-E254A and stained for acetylated tubulin. Images show cells at DIV1. All scale bars represent 10 microns. B) Mean intensity value of acetylated tubulin signal observed in the whole cell. Colors indicate biological replicates. Bars are mean values for all data points ± SEM. p-value determined by Student’s t-test. C) Graphical overview of neurite numbering system depicting the number of the longest neurite as N1 with each successive neurite increasing in number moving clockwise from N1. D) Mean intensity value of acetylated tubulin signal observed in each of the neurites up to N6. p-value determined by Student’s t-test. E) Mean intensity value of acetylated tubulin signal observed in longest neurite as a fraction of the signal per cell. p-value determined by Student’s t-test. F) Extracted, fixed neurons co-expressing GFP-MACF18 with either TUBA1A-WT or TUBA1A-E254A and stained for detyrosinated tubulin. Images show cells at DIV1. All scale bars represent 10 microns. G) Mean intensity value of detyrosinated tubulin signal observed in the whole cell. p-value determined by Student’s t-test. H) Mean intensity value of detyrosinated tubulin signal observed in longest neurite as a fraction of the signal per cell. p-value determined by Student’s t-test. I) Mean intensity value of detyrosinated tubulin signal observed in each of the neurites up to N6. See Supplemental Figure 3 for all neurites. p-value determined by Student’s t-test. J) Extracted, fixed neurons co-expressing GFP-MACF18 with either TUBA1A-WT or TUBA1A-E254A and stained for α-tubulin (DM1A) or β-tubulin (ab15568). Images show cells at DIV1. All scale bars represent 10 microns. K) Mean intensity value of α-tubulin signal observed in the whole cell. p-value determined by Student’s t-test. L) Mean intensity value of β-tubulin signal observed in the whole cell. p-value determined by Student’s t-test. M) Mean intensity value of α-tubulin signal observed in the whole cell after cold shock. p-value determined by Student’s t-test. N) Mean intensity value of β-tubulin signal observed in the whole cell after cold shock. p-value determined by Student’s t-test. O) Mean intensity value of α-tubulin signal observed in each of the neurites up to N6 after cold shock. p-value determined by Student’s t-test. P) Mean intensity value of beta tubulin signal observed in each of the neurites up to N6 after cold shock. p-value determined by Student’s t-test.

To measure α-tubulin detyrosination in microtubules, we extracted soluble proteins before fixing and staining. Identifying transfected cells is a challenge in this experiment, because co-expressed cytosolic GFP is lost from cells during soluble protein extraction. Co-expressed GFP-MACF18 is greatly diminished during soluble protein extraction; however, a small amount of signal can still be detected, and we used this to identify transfected cells for analysis (Figure 3F). Under these conditions, we find that α-tubulin detyrosination decorates discrete regions within neurites and adjacent to the nucleus in the soma (Figure 3F). Enrichment of detyrosinated microtubules surrounding the nucleus is reminiscent of previous observations in HeLa cells (Yue 2023, Yue 2026). These discrete regions of signal were less apparent in separate experiments where we fixed and stained cells without first extracting soluble proteins (Figure S3A and B). Therefore, our experiments with extraction likely represent a more accurate depiction of the distribution of α-tubulin detyrosination in microtubule polymer. We find that cells expressing TUBA1A-E254A exhibit levels of microtubule detyrosination per cell that are similar to control cells (Figure 3G; p = 0.93) However, microtubule detyrosination is significantly enriched in the longest neurite compared to other neurites in TUBA1A-E254A expressing cells, while control cells do not show enrichment in any particular neurite (Figure 3I; p = 0.02). This suggests that lattice expansion and twist do not increase overall α-tubulin detyrosination, but may promote its enrichment in the nascent axon.

To address the possibility that increased α-tubulin lysine 40 acetylation and polarized detyrosination are attributable to an increased amount of microtubule polymer, we used three experiments to compare the amount of microtubule polymer in transfected cells expressing TUBA1A-E254A to control transfected cells expressing TUBA1A-WT. First, we measured the amount of microtubule labeling by SPY555-tubulin, a fluorescent probe that binds microtubules in living cells (Lukinavičius 2014; Videos 3 and 4). Our results show similar levels of SPY555-tubulin signal per cell in control cells and cells expressing TUBA1A-E254A, and similar levels in individual neurites (Figure S3C-E). Second, we used immunocytochemistry to measure the amount of α-tubulin and β-tubulin remaining after soluble protein extraction and fixation, reasoning that this represents tubulin in stable microtubule polymer. Our results show similar levels of α- and β-tubulin signal after soluble protein extraction in control cells and cells expressing TUBA1A-E254A (Figure 3J-L). Finally, to test whether cells expressing TUBA1A-E254A contain more stable microtubules than control cells, we exposed DIV1 cells to cold shock, which destabilizes labile microtubules and leads to neurite retraction (Hoff 2022). We incubated DIV1 cells for 4 hours at 4°C before extracting soluble protein and fixing and staining for α- and β-tubulin. Our results show that cells expressing TUBA1A-E254A and control cells expressing TUBA1A exhibit similarly decreased levels of α- and β-tubulin signal per cell after incubation at 4°C (Figure 3M and N). However, when comparing individual neurites we noticed that cells expressing TUBA1A-E254A exhibit significantly more α- and β-tubulin signal in the longest neurite compared to the longest neurite in control cells (Figure 3O and P). This indicates that expression of TUBA1A-E254A increases microtubule stability in the nascent axon, but not throughout the cell. We conclude that TUBA1A-E254A expression affects α-tubulin lysine 40 acetylation and detyrosination through different mechanisms. α-tubulin lysine 40 acetylation is increased throughout TUBA1A-E254A expressing cells and not attributable to increased microtubule polymer, suggesting that the expanded and twisted lattice may directly promote acetylation. In contrast, the polarization of detyrosinated α-tubulin correlates with increased microtubule stability in the nascent axon, suggesting an interdependency between detyrosination and local microtubule stabilization.

### Neuronal MAPs respond to altered microtubule lattice conformations

Our results thus far suggest that MAPs that are important for neuronal morphogenesis and are responsive to PTMs may exhibit altered activities in DIV1 neurons expressing TUBA1A-E254A. Active Kinesin-1 localizes to microtubules in the nascent axon and selectively binds to microtubules with expanded lattices (Nakata and Hirokawa 2003, Hammond 2010, Peterson 2014, Peet 2018, Shima 2018). MAP2 localizes to the microtubules in dendrites, is excluded from the nascent axon, and selectively binds to microtubules with compacted lattices (Kosik and Finch 1987, Siahaan 2022). We examined the distributions of Kinesin-1 and MAP2 in DIV1 neurons by immunocytochemistry. For these experiments, we compared the total protein levels in cells without extraction to the fraction of proteins bound to microtubules that remain following detergent extraction. In unextracted cells, Kinesin-1 localizes throughout the soma and neurites, consistent with autoinhibition of microtubule binding creating an abundant population of cytoplasmic, inactive Kinesin-1 (Figure 4A; Figure S4A; Yip 2016, Kelliher 2018, Ashaduzzaman 2026). Average Kinesin-1 signal per cell is similar in cells expressing TUBA1A-E254A and control cells, reflecting similar levels of Kinesin-1 expression (Figure S4B; p = 0.636). In extracted cells, which represent the population of Kinesin-1 that is bound to microtubules, we find regions of Kinesin-1 enrichment, particularly at the distal ends of neurites (Figure 4A). Average Kinesin-1 signal per cell is increased in TUBA1A-E254A expressing cells compared to controls (Figure 4B; p = 0.03). A subset of TUBA1A-E254A expressing cells exhibit higher levels of Kinesin-1 in the longest neurite (Figure 4C-D; p = 0.022). These results indicate that increasing lattice expansion and twist does not affect Kinesin-1 expression at DIV1 but does promote the recruitment of Kinesin-1 to microtubules in the longest neurite.

**Figure 4.**
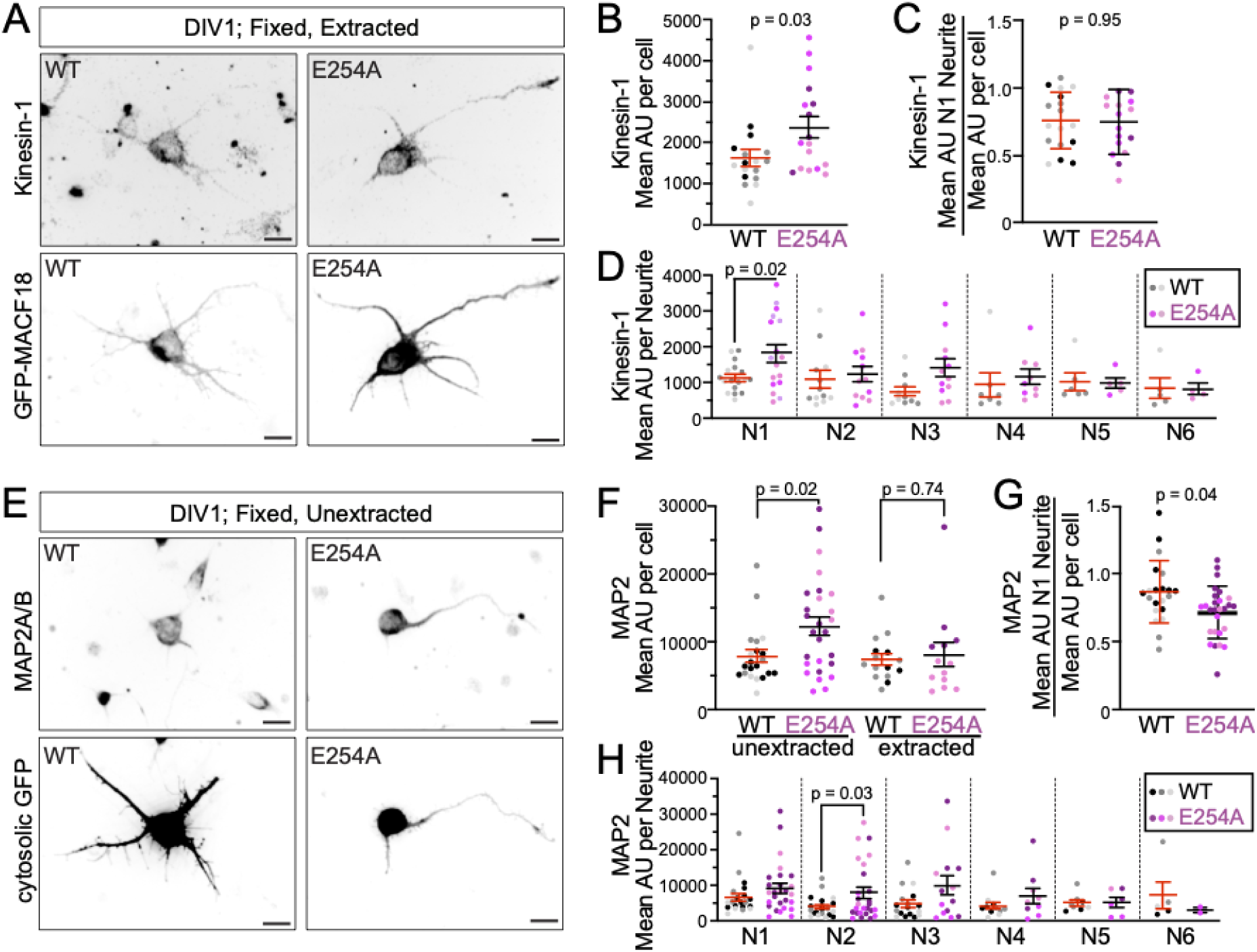
Kinesin-1 and MAP2 response to expression of TUBA1A-E254A in primary rat neurons. A) Extracted, fixed neurons co-expressing GFP-MACF18 with either TUBA1A-WT or TUBA1A-E254A and stained for Kinesin-1. Images show cells at DIV1. All scale bars represent 10 microns. B) Mean intensity value of Kinesin-1 signal observed in the whole cell, in extracted cells. Bars are mean values for all data points ± SEM. p-value determined by Student’s t-test. C) Mean intensity value of Kinesin-1 signal observed in longest neurite as a fraction of the signal per extracted cell. p-value determined by Student’s t-test. D) Mean intensity value of Kinesin-1 signal observed in each of the neurites up to N6 in extracted cells, using the numbering system depicted in Figure 3C. p-value determined by Student’s t-test. E) Unextracted, fixed neurons co-expressing GFP-MACF18 with either TUBA1A-WT or TUBA1A-E254A and stained for MAP2A/B. Images show cells at DIV1. All scale bars represent 10 microns. F) Mean intensity value of MAP2A/B signal observed in the whole cell in unextracted cells. p-value determined by Student’s t-test. G) Mean intensity value of MAP2A/B signal observed in longest neurite as a fraction of the signal per cell, in unextracted cells. p-value determined by Student’s t-test. H) Mean intensity value of MAP2A/B signal observed in each of the neurites up to N6, in unextracted cells. p-value determined by Student’s t-test.

Examination of MAP2 yielded unexpected results. Neurons express multiple isoforms of MAP2, which play distinct roles during development. For our experiments, we used an antibody that detects the high molecular weight isoforms, MAP2A and MAP2B. The low molecular weight isoform MAP2C is the majority isoform in immature neurons and MAP2A/B become the majority isoforms in mature neurons (Przyborski and Cambray-Deakin 1995, Represa 1997). In unextracted cells, MAP2A/B localizes throughout the soma and neurites, reflecting both microtubule-bound and unbound populations (Figure 4E). Cells expressing TUBA1A-E254A exhibit a 2-fold increase in average MAP2A/B signal per cell, compared to controls (Figure 4E and F; p = 0.02). In separate experiments, we compared the levels of MAP2A/B in unextracted cells to the levels of ectopically expressed TUBA1A-WT or TUBA1A-E254A as detected by the internal 6xHis tag. We find that levels of MAP2A/B appear to exhibit a dose-response relationship with TUBA1A-E254A expression, (R^2^ =0.81 for TUBA1A-E254A, 0.05 for TUBA1A-WT; Figure S4C). We did not observe increased MAP2A/B signal in the longest neurites of cells expressing TUBA1A-E254A (Figure 4G and H). Together, these results suggest that increasing lattice expansion and twist promotes increased MAP2 protein levels.

### MAP2 limits extension of the longest neurite

Our observation that MAP2A/B levels increase in TUBA1A-E254A expressing cells suggest a homeostatic response to increased lattice expansion and twist involving upregulation of MAPs that favor and/or create compacted microtubule lattice. This model predicts that MAP2A/B expression might limit the effects of TUBA1A-E254A on neuronal morphogenesis to limit neurite extension and/or prevent the formation of multiple axons. To test this prediction, we performed an epistasis experiment using CRISPR interference (CRISPRi) to inhibit MAP2 transcription in primary rat neurons that also express either TUBA1A-WT or TUBA1A-E254A (Figure 5A; Larson 2013). We tested several single guide RNA (sgRNA) candidates and identified one (sg3) that led to a strong reduction in MAP2A/B levels, compared to control experiments using a ‘no target’ sgRNA with poor homology to any sequence in the rat genome (ctrl; Figure 5A; see Materials and Methods). MAP2A/B protein abundance is significantly reduced as measured by immunocytochemistry in DIV1 neurons expressing sg3 and catalytically dead CAS9 (dCAS9), which can be identified by co-expressed H2B-mCherry (Figure 5B and C). We then co-transfected primary neurons with plasmids for MAP2 CRISPRi and α-tubulin expression, and identified co-transfected cells based on H2B-mCherry and GFP-MACF18, respectively. Our results show that MAP2 inhibition combined with wild-type TUBA1A expression is sufficient to increase the length of the longest neurite at DIV1, without altering total neurite length (Figure 5D-G). These effects are similar to those in TUBA1A-E254A expressing cells. However, combining MAP2 inhibition with TUBA1A-E254A expression did not create an additive increase in the length of the longest neurite (Figure 5F). These results suggest that MAP2 normally limits the early extension of the longest neurite. Either MAP2 depletion or TUBA1A-E254A expression accelerates the extension of the longest neurite at DIV1, but combining these conditions does not create an additive effect.

**Figure 5.**
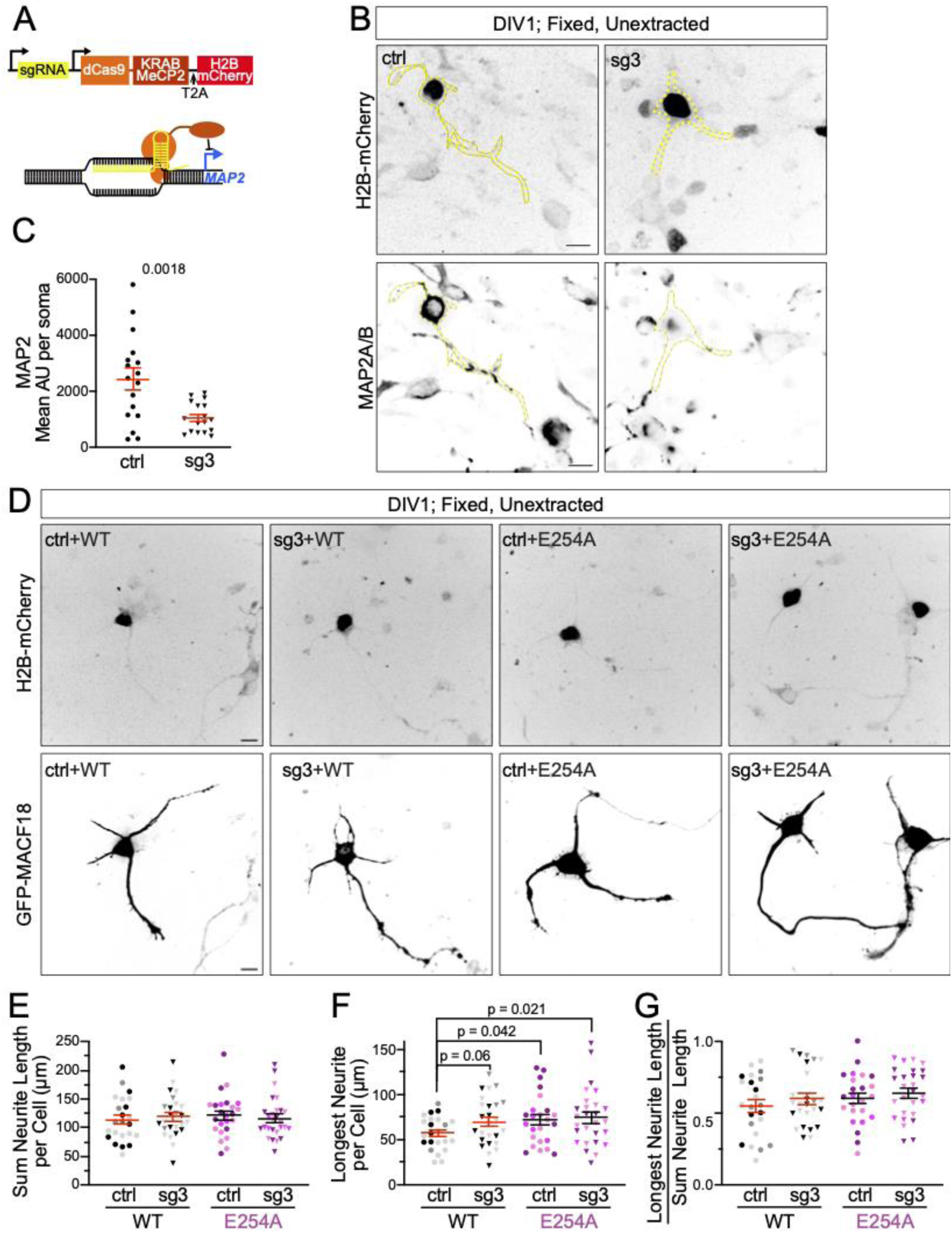
MAP2 knockdown by repression with CRISPRi results in expanded lattice phenotypes in primary rat neurons. A) Graphical overview of the CRISPRi approach to inhibit transcription of the MAP2 locus. B) Unextracted, fixed neurons co-expressing H2B-mCherry with either sgRNA targeted to a no locus control (ctrl) or an sgRNA targeted to the MAP2 promoter (sg3) and stained for MAP2. Images show cells at DIV1. All scale bars represent 10 microns. C) Mean intensity value of MAP2 signal observed in the whole cell of unextracted cells. Bars are mean values for all data points ± SEM. p-value determined by Student’s t-test. D) Unextracted, fixed neurons co-expressing the ctrl or sg3 and the GFP-MACF18 plasmid either with TUBA1A-WT or TUBA1A-E254A. Images show cells at DIV1. All scale bars represent 10 microns. E) Sum of all neurite lengths per cell at DIV1. Colors indicate biological replicates. Bars are mean values for all data points ± SEM. P-value determined by Student’s t-test. F) Length of longest neurite per cell at DIV1. p-value determined by Student’s t-test. G) Ratios of the longest neurite length to sum of neurite lengths per cell at DIV1. p-value determined by Kolmogorov-Smirnov t-test.

### Microtubule lattice conformation regulates neuron development pace in vivo

We next examined the impact of microtubule lattice conformation on neuronal morphogenesis, migration, and axon extension across the corpus callosum in vivo. During brain development in mice, neocortical neurons are produced from progenitors in the ventricular zone. Newly born neurons adopt a multipolar state by extending and retracting multiple neurites, ultimately stabilizing two neurites that contact radial glia cells and support migration toward the cortical plate. The trailing neurite will become the axon, and upon arrival at the cortical plate the axon extends across the midline of the brain to synapse neurons in the opposite hemisphere.

We used in utero electroporation (IUE) to co-express TUBA1A-E254A along with cytoplasmic GFP, or cytoplasmic GFP alone as a control, in a subpopulation of neocortical neural progenitor cells in the ventricular zone of embryonic day 15.5 (E15.5) mice (Figure 6A-B). Three days later (E18.5), brains were collected, sectioned, and immuno-stained against GFP to identify control or TUBA1A-E254A expressing newborn neurons. By E18.5, the radial migration of newly born GFP+ neurons to the upper layers of the neocortex in control mice was well underway, while the TUBA1A-E254A neurons lagged (Figure 6C-E). This phenotype is evidenced by the significant increase in abundance of GFP+ neurons in the subventricular/ventricular zone compared to control neurons at E18.5 (quintile 1; Figure 6C-E). The axons of GFP+ neurons at E18.5 extend both towards the midline, contralateral, and away from the midline towards the same hemisphere, ipsilateral, in the control neocortex. In TUBA1A-E254A brains there is an abundance of ipsilateral neurite extensions and a diminished population of neurite extensions crossing the midline as part of the corpus callosum compared to controls (Figure 6 C; contralateral left; ipsilateral right).

**Figure 6.**
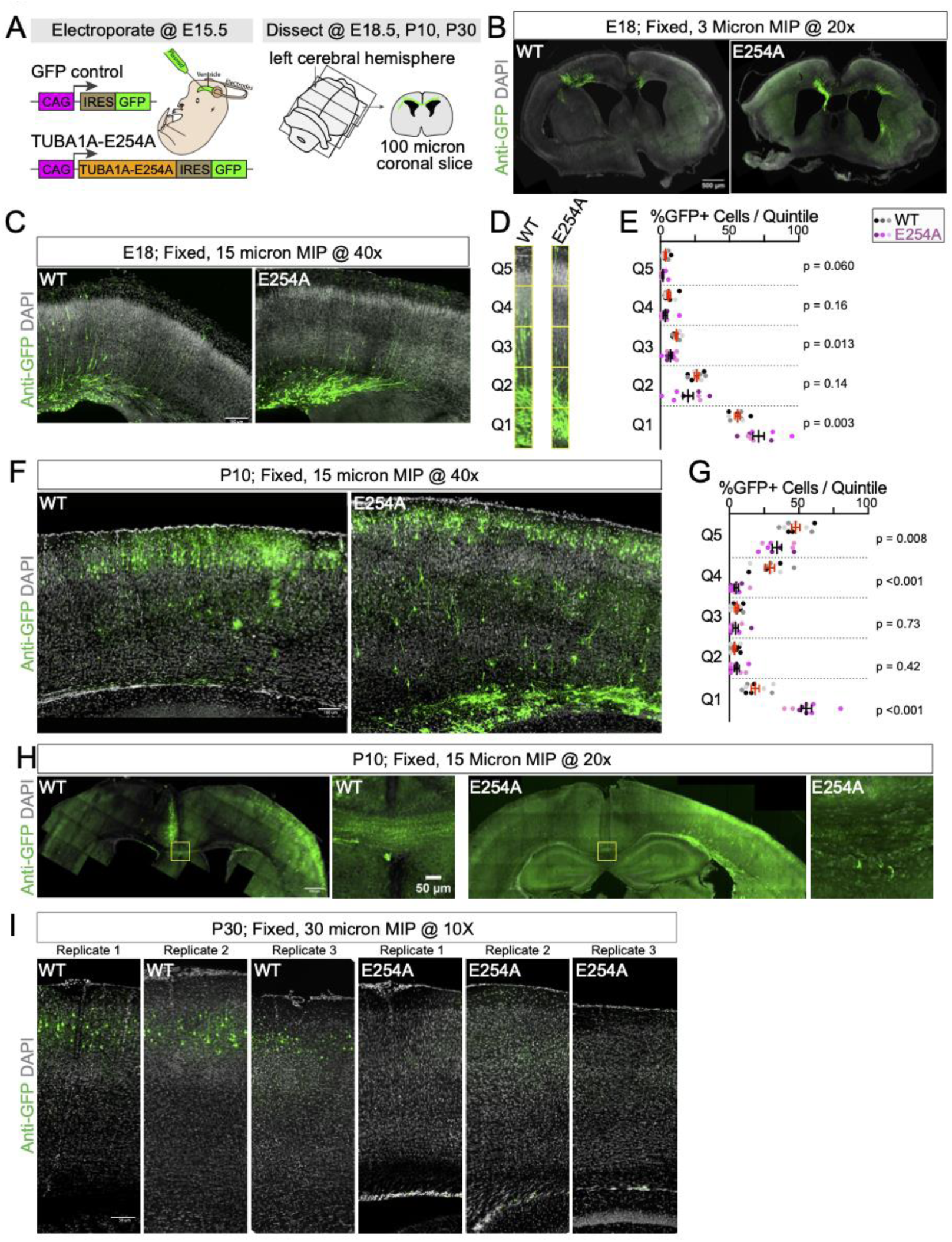
TUBA1A-E254A disrupts neuronal development in vivo. A) Diagram of IUE experiment. B) 20x 3-micron maximum intensity projection (MIP) of E18 TUBA1A-WT and TUBA1A-E254A coronal slices. C) 40x 15-micron maximum intensity projection (MIP) of E18 TUBA1A-WT and TUBA1A-E254A coronal slices. The tissue is oriented so that the midline is to the left. D) 40x zoom to cortical columns of E18 TUBA1A-WT and TUBA1A-E254A coronal slices. E) Percentage of GFP+ cells in each quintile of the E18 cortical columns. Bars are mean values for all data points ± SEM. p-value determined by Student’s t-test. F) 40x 15-micron maximum intensity projection (MIP) of P10 TUBA1A-WT and TUBA1A-E254A coronal slices. The tissue is oriented so that the midline is to the left. G) Percentage of GFP+ cells in each quintile of the P10 cortical columns. Bars are mean values for all data points ± SEM. p-value determined by Kolmogorov-Smirnov test. H) 20x 15-micron maximum intensity projection (MIP) of whole coronal slices at P10 from pups expressing TUBA1A-WT or TUBA1A-E254A. I) 10x 30-micron maximum intensity projection (MIP) of cortical columns from coronal slices at P30 from pups expressing TUBA1A-WT or TUBA1A-E254A, with 3 replicates for each condition.

To compare migration outcomes, we examined separate animals which were similarly electroporated at E15.5 but brains were collected at post-natal day 10 (P10). Control neurons have migrated from the subventricular/ventricular zone to the top of the cortical plate by this timepoint, 76% of electroporated control cells are located in the uppermost cortical layers (quintiles 4 and 5; Figure 6F-G). In contrast, only 37% of neurons expressing TUBA1A-E254A are located in the uppermost layers by P10, and 55% remain near the ventricle compared to 18% in controls (quintile 1; Figure 6F-G).

By this timepoint, the extension of axons contralaterally across the midline to form the corpus callosum has occurred and the myelination of these axons is underway. These corpus callosum forming axons are visible in the control brains but largely absent in the TUBA1A-E254A brains (Figure 6H). Fewer axons are found in the corpus callosum crossing the midline to the contralateral side in E254A brains compared to controls (Figure 6H). These persistent defects in radial migration and callosal axon extension observed at P10 led us to ask whether neurons expressing TUBA1A-E254A ultimately survive, since projection neuron survival is partially dependent on trophic support from their targets (Conti and Manzoni 1994, Catapano 2001). To assess the long-term fate of TUBA1A-E254A-expressing neurons, we performed IUE at E15.5 and examined brains at P30. While GFP+ neurons were readily apparent in control brains, no GFP+ neurons were detected in TUBA1A-E254A brains at this timepoint (Figure 6I). These results suggest that the defects in neuronal migration and axon extension associated with altered microtubule lattice conformation ultimately compromise neuronal survival, potentially as a consequence of the failure to establish appropriate connectivity.

## DISCUSSION

The conformation of αβ-tubulin heterodimers in the microtubule lattice is now emerging as a layer information that regulates cytoskeletal networks during critical biological processes. Polarization is a critical process in neurons and requires regulated remodeling of microtubule networks. We show in this work that altering tubulin conformation in cultured neurons by expressing a GTP-locked form of αβ-tubulin heterodimers is sufficient to accelerate both the morphological and molecular polarization of neurons. We also show that expressing GTP-locked αβ-tubulin heterodimers in the developing mouse brain disrupts the polarity and migration of newly born cortical neurons, and disrupts axon extension across the corpus callosum. We propose that lattice conformation promotes axon formation through the polarized recruitment of MAPs and PTMs, but that lattice conformation must be carefully modulated in vivo to enable proper polarization and response to extracellular cues.

An innovative aspect of our study is the use of the TUBA1A-E254A α-tubulin mutant to alter microtubule lattice conformation in cells. Previous studies have used drugs to stabilize specific lattice conformations in cultured cells, with Taxol used to stabilize the expanded conformation (Yue 2026, Hotta 2026, de Jager 2025, Yue 2023, Estévez-Gallego 2020, Mitchison 2014, Alushin 2014, Hammond 2010, Witte 2008, Löwe 2001, Jordan 1993, von Massow 1989, Black 1987). The TUBA1A-E254A mutant provides the unique advantages of 1) specifically blocking GTP hydrolysis to trap the prehydrolysis conformation of tubulin heterodimers, and 2) enabling targeting to cells in vitro or in vivo for comparison across context. We find that primary neurons expressing TUBA1A-E254A exhibit phenotypes consistent with the effects of Taxol, including increased microtubule decoration by CAM2-MBD and Kinesin-1, decreased frequency of catastrophes, and increased α-tubulin lysine 40 acetylation (Figure 1C and F, 3A and B). However, our results with TUBA1A-E254A expression also show some differences from previous studies that used Taxol treatment to alter tubulin conformation. Whereas Taxol treatment decreases EB protein localization to microtubules, TUBA1A-E254A expression appears to shift EB protein localization to regions along microtubules, based on the localization of the EB-sensor MACF18 (Figure 1D and G; S1C-I). In addition, Taxol treatment was previously shown to induce the formation of multiple axons in primary neurons, each with distally accumulated Kinesin-1 (Witte 2008), while our experiments with TUBA1A-E254A expression accelerate the extension of the nascent axon with accumulated Kinesin-1 but do not form multiple axons. One explanation for this difference is that Taxol binds noncovalently to tubulin in microtubules and may therefore elicit transient effects across a larger proportion of microtubules in a cell through cycles of binding and unbinding. In contrast, TUBA1A-E254A heterodimers persist in a GTP-like state and may therefore elicit more sustained effects because they are trapped in assembled microtubules and only escape if and when those microtubules depolymerize. A second explanation is that the tubulin conformation created by drugs like Taxol may be structurally distinct from the conformation created by blocking GTP hydrolysis. In light of recent evidence revealing a spectrum of potential microtubule lattice conformations both in regard to axial dimer length and protofilament twist, it is perhaps unsurprising that Taxol and TUBA1A-E254A create nonidentical effects in cells. Deciphering the precise mechanistic consequences of conformational features, for example axial dimer length versus protofilament skew, will lead to a greater understanding of how cells leverage tubulin conformation for biological outcomes.

How does microtubule lattice expansion and twist promote neuronal polarization? Previous studies using in vitro reconstitution with purified proteins demonstrate that lattice conformation modulates the microtubule binding of Kinesin-1 and several MAPs, including MAP2. Our finding that levels of microtubule-bound Kinesin-1 increase in cells expressing TUBA1A-E254A is consistent with the motor exhibiting stronger affinity for the expanded lattice (Nakata 2011, de Jager 2025). Furthermore, our finding that microtubule-bound Kinesin-1 increases in the longest neurite suggests that expressing TUBA1A-E254A amplifies polarized recruitment (Figure 4D). A previous study of Kinesin-1 dynamics in living neurons showed that the motor transiently visits multiple neurites before stably accumulating in the nascent axon (Jacobsen 2006). We speculate that the precocious accumulation of Kinesin-1 in the longest neurite of cell expressing TUBA1A-E254A may be explained by stronger lattice affinity promoting retention of the motor in one neurite, at the expense of allowing it to sample multiple neurites. In this model that lattice expansion acts not as a polarity cue, per se, but instead as an amplifier that increases recruitment of select MAPs to the nascent axon.

Conversely, our results for MAP2 suggest that lattice expansion may also stimulate a response that restricts axon extension. Cellular levels of the MAP2A/B isoforms are increased in DIV1 neurons expressing TUBA1A-E254A, particularly in the somatodendritic compartment (Figure 4E-H). However, the amount of MAP2A/B bound to microtubules, as revealed after soluble protein extraction, is not different in neurons expressing TUBA1A-E254A (Figure 4F). Together, our results suggest that cellular levels of MAP2A/B protein respond to the abundance of expanded lattice. Whether this change is attributable to changes in *MAP2* transcription, mRNA processing, translation, or decreased protein degradation is unclear and will require further investigation. Increasing MAP2 levels could limit microtubule lattice expansion since MAP2 both compacts the microtubule lattice itself and inhibits the activity of Kinesin-1 (Massow and Mandelkows 1989, Lopez and Sheetz 1993, Gumy 2017, Siahaan 2022). This could dampen positive feedback between Kinesin-1 and microtubule lattice expansion, limiting the extension of the nascent axon and perhaps preventing the emergence of multiple axons. Whether this response is unique to MAP2 or shared by other MAPs will be an important area for further investigation.

Our results also shed new light on the roles of tubulin PTMs in the polarization of the neuronal microtubule network. Our finding that neurons expressing TUBA1A-E254A exhibit increased lysine 40 acetylation throughout the cell indicates that acetylation is unlikely to provide an instructive cue for axon formation. The 2-fold increase in lysine 40 acetylation per cell does not coincide with a significant increase in total microtubule polymer, indicating that microtubule lattices with TUBA1A-E254A may be more amenable to acetylation (Figure 3A-B). This could be explained by recent evidence that expanded and twisted lattice conformations increase the activity of alphaTAT1, the enzyme that acetylates α-tubulin lysine 40, leading to an increase in the levels of acetylation as seen in cell models (Egoldt 2026). Detyrosination is generated by at least two PTM writers, VASH/SVBP and MATCAP1, which are also documented to exhibit increased activity on expanded microtubule lattices (Yue 2023, Yue 2026). We do not see increased detyrosination throughout the cell in TUBA1A-E254A expressing neurons, but instead observe a slight enrichment of detyrosination in the longest neurite (Figure 3F-I). This suggests that detyrosination activity is controlled locally, rather than targeting all microtubule lattices with TUBA1A-E254A in the cell.

Whereas our evidence in vitro suggests that increasing abundance of microtubule lattice expansion and twist can accelerate neuronal polarization, our experiments in the developing mouse brain demonstrate that this increase disrupts neuronal development. Collectively, our findings highlight critical roles for microtubule lattice conformation in at least three aspects of neuronal development – polarization, migration, and axon extension across the corpus callosum. TUBA1A-E254A expression disrupts neuronal polarization underlying radial cortical neuron migration (Figure 6C-G). The extension of long neurites away from the midline is not disrupted. This response may suggest that neuronal subtypes respond differently to an increase in microtubule lattice expansion. The aberrant polarization of these neurons likely limits their ability to migrate radially, as demonstrated by the depletion of cortical neurons postnatally (Figure 6G). Why a subset of neurons expressing TUBA1A-E254A do successfully migrate to the cortical plate is unclear but may be attributable to the timing of electroporation relative to the differentiation of those cells, or to the levels of TUBA1A-E254A expression. Regardless, TUBA1A-E254A expressing cells that do migrate successfully provide an opportunity to observe a later phenotype of defective axon extension across the corpus callosum (Figure 6H). We propose that newly born neurons normally control the abundance, location, and timing of lattice conformations to polarize and extend the microtubule networks in response to the extracellular signals that guide brain development.

The work presented here seeks to unravel the cellular consequences for dysregulation of microtubule lattice conformations in polarizing neurons. Going forward, it will be crucial to connect these results to the rapidly emerging links between microtubule lattice conformations and signaling pathways that are relevant to developmental biology and tubulin associated pathophysiology.

## MATERIALS AND METHODS

### TUBA1A plasmids

Plasmids used in this study are listed in Table S1, and oligonucleotides used for plasmid constructions are listed in Table S2. The coding region of the human TUBA1A gene, (NCBI: 7846; Ensembl: ENSG00000167552.18) including a 6X-His tag inserted between codons I42 and G43, was amplified using oligonucleotides #1042 and #1043, and this product was then cloned by Gibson assembly into either plasmid pJM422 or pJM795, that was digested with PstI, creating plasmids pJM548 and pJM974, respectively. Plasmid pJM548 co-expresses TUBA1A and cytoplasmic GFP using a CAG promoter and an internal ribosome entry site (IRES from pCig2 vector made by Hand et al., 2005), while pJM974 co-expresses TUBA1A and the dimerized 18 amino acid fragment containing the SxIP domain of MACF fused to eGFP, GFP-MACF18. QuikChange Lightning Site-Directed Mutagenesis Kit (Agilent Technologies, Santa Clara, CA) with oligonucleotides #1071 and #1072 was used to introduce the TUBA1A-E254A substitution into TUBA1A. Mutation was confirmed by whole plasmid sequencing (Plasmidsaurus, Inc).

### Primary cortical neuron cultures

The frontal cortex was dissected from postnatal days 0–1 male and female neonatal Sprague-Dawley rats. Dissociated cultures were obtained from both male and female pups. Cortices were digested at room temperature for 45 minutes using papain solution composed of 20 units/mL papain (Worthington Biochem, LS003126), 1.5 mM CaCl_2_ (Sigma-Aldrich, 223506), 0.5 mM EDTA (Fisher Scientific, BP118-500), 1 mM NaOH (Fisher Scientific, BP359-500), and 0.2 mg/mL cysteine (Sigma-Aldrich, C6852) in 10 ml dissection saline. Digested cortices were washed six times with Minimal Essential Media (MEM) (Life Technologies, Carlsbad, CA, 11090-081). Cortices were dissociated with a wide-bore pipette in 3 mL of MEM then transferred to a fresh tube. This step was repeated yielding 6 mL of single cells suspended in MEM. 4 µg of plasmid were introduced to 4 × 10^6^ dissociated neurons using Amaxa rat nucleofector kit (Lonza Bioscience, VPG-1003). Amaxa-nucleofected neurons plated at 500,000 cells per 35 mm poly-D-lysine-coated glass bottom dish (WillCo Wells, HBST-3522), or 150,000 cells per iBidi µ-Dish 35 mm Quad (iBidi, 80416), in MEM containing 10% fetal bovine serum (FBS) (Sigma-Aldrich, F4135), 1% penicillin/streptomycin (Gibco, 15070-063), and 25 µM L-glutamine (Gibco, 25030081). After 2 hours in culture, the supplemented MEM media was replaced with new supplemented MEM media. At 24 hours after plating, or DIV1, supplemented MEM media was replaced with Neurobasal-A (NBA) (Life Technologies, 10888-022), media supplemented with 2% B27 (Gibco, 17504-044), 2 mM GlutaMax (Fisher Scientific 35050061), and 10 µM uridine/fluoro-deoxyuridine (Sigma-Aldrich, U3003/F0503). Neurons were maintained in a 37°C humidified incubator with 5% CO2. NBA media was refreshed every 3 days afterwards until cells were live imaged or fixed and stained.

### Antibodies

Primary antibodies used were: Chicken polyclonal anti-MAP2 (Novus Biologicals Cat# NB300-213, RRID: AB_2138178; 1:2000 for ICC), Mouse monoclonal anti-6x-His-Tag (clone 4A12E4; Thermo Cat# 37-2900, RRID: AB_2533309; 1:100 for ICC), Mouse monoclonal anti-Acetylated-Tubulin (clone 6-11B-1; Sigma-Aldrich Cat# T7451; RRID: AB_609894; 1:1000 for ICC), Rabbit monoclonal anti-Detyrosinated-Tubulin (clone RM444; a kind gift from Dr. Ryoma Ohi (University of New Mexico); 1:1000 for ICC), Rat monoclonal anti-Tyrosinated-Tubulin (clone YL1/2; a kind gift from Dr. Kristen Verhey; 1:500 for ICC), and Mouse monoclonal anti-Kinesin-1 (clone H2; Sigma-Aldrich Cat# MAB1614; RRID: AB_94284; 1:1000 for ICC). Secondaries antibodies used for ICC were: Goat anti-Chicken IgY (H+L) Alexa Fluor™ 568 (Thermo A-11041), Goat anti-Mouse IgG (H+L) Alexa Fluor™ 568 (Thermo A-11004), Goat anti-Mouse IgG (H+L), Alexa Fluor™ Plus 647 (Thermo A32728), Goat anti-Rabbit IgG (H+L), Alexa Fluor™ 488 (Thermo A-11008), Goat anti-Rabbit IgG (H+L), Alexa Fluor™ 568 (Thermo A-11011).

### Neuron immunocytochemistry

Primary cortical neurons were washed with phosphate-buffered saline (PBS) (Gibco, 10010023) followed by PHEM buffer, containing 60 mM PIPES (Sigma-Aldrich, P6757), 25 mM HEPES (Sigma-Aldrich, H3375), 10 mM EGTA (Sigma-Aldrich, E3889), 2 mM MgCl_2_ (Acros, 223211000), and 0.005% Triton-X (Sigma-Aldrich, T9284). For experiments where soluble proteins were extracted, neurons were then treated with extraction buffer containing 0.01% Triton-X and 10 µM Taxol (LC Labs, P-9600) in 0.075% DMSO (Fisher, M-1739) in PHEM buffer for 5 minutes at room temperature. Cells were fixed with a solution of 4% PFA (Sigma-Aldrich, 158127) and 0.1% glutaraldehyde (Sigma-Aldrich, G7776) in PBS for 10 minutes at room temperature, washed with PBS, then blocked with blocking buffer, 3% BSA (Fisher, 50-253-893) and 0.2% Triton-X in PBS. Cells were reduced with 10 mg/mL sodium borohydride (Fisher, S678-10) in an equal mixture of PBS and methanol (Acros, 177150050) for 7 minutes at room temperature, then washed three times with PBS. Cells were incubated with blocking buffer for 20 minutes at room temperature. Immunostaining was performed using primary antibodies listed in the STAR Key Resources Table. Primary antibody was diluted in blocking buffer and incubated overnight at 4°C in a dark humidified chamber. After primary antibody staining, cells were washed three times with PBS. The secondary antibodies listed in the STAR Key Resources Table were diluted 1:200 in blocking buffer and 1% normal goat serum (Vector Laboratories, S-1000-20) and incubated for 30 minutes at room temperature in a dark humidified chamber. Cells were sealed with aqueous mounting media containing DAPI (DAPI Fluoromount-G, SouthernBiotech, 0100-20), then if using a 35 mm dish cells were sealed with the addition of a glass coverslip.

Cells were imaged on an inverted microscope (Ti Eclipse) with a 40x Plan Fluor (NA 1.3) oil objective or 100x Plan-Apochromat (NA 1.43) oil objective lens (Nikon), a spinning disk (Yokogawa X1), and a super resolution via optical resampling (SoRa) unit (Yokogawa CSU-W1 SoRa). Images were captured with a scientific complementary metal oxide semiconductor camera (sCMOS) from Teledyne (Photometrics Prime 95B Back Illuminated Scientific sCMOS, Teledyne Technologies). All images were acquired with SlideBook (3i) software. For all cells imaged but not deconvolved, a Z-series covering a varying range from 1-6 µm at 0.5 µm steps was acquired.

For super resolution, images were captured using a 100x objective lens with a 2.8x magnification changer to achieve 280x magnification. The Microvolution algorithm in SlideBook was applied to a z-stack of 31 slices with a 100-nanometer step size to deconvolve the emission sources to an XY resolution of ∼200 nanometers. Figure 1B-C were deconvolved using this approach.

### Neuron morphology and PTM/MAP analysis

All images were analyzed using ImageJ (National Institute of Health). PTM or MAP fluorescent signals were quantified from each cell by drawing polygon ROIs around the entire PTM or MAP fluorescent signals were quantified from each cell by drawing polygon ROIs around the entire cell then drawing a rough ROI around each neurite and the soma. This was followed by use of the AND ROI combination command between each neurite ROI and the whole cell ROI to generate final ROIs for measurements. For consistency within each individual cell, the ROIs were first traced using transfection marker GFP signal (either cytoplasmic-GFP or GFP-MACF18), saved, and then used to measure signal from the different channels. To measure the mean signal per each neurite per cell we traced an ROI around each neurite and the soma. The AND ROI combination command between each neurite ROI and the whole cell ROI was applied to generate ROIs for neurite measurements. For consistency within each individual cell, the ROIs were first traced using transfection marker GFP signal (either cytoplasmic-GFP, GFP-MACF18 or H2B-mCherry), saved, and then used to measure signal from the different channels.

### Neuron microtubule dynamics

To measure microtubule dynamics and EB comets, cortical neuron cultures were transfected with pCIG2 plasmids co-expressing TUBA1A and GFP-MACF18, as described above. During live imaging, cells were kept at 37°C and 5% CO2 with a stage-top incubation system with both temperature and CO2 control during image acquisition. Images were acquired on an inverted microscope spinning disk confocal microscope; described above. A Z-series covering a 3 µm range at 0.5 µm steps was acquired every 1 or 2 seconds for 1 or 2 min. GFP-MACF18 comets were analyzed using the TrackMate. The TrackMate parameters include: DoG detector (diameter: 1 micron; initial quality threshold: 0; sub-pixel localization: TRUE; no initial thresholding; start frame > 1; end frame < last frame; signal to noise ration filter: 0.33; quality filter: variable to remove 25% of original spots); Advanced Kalman Tracker (initial search radius: 1.5 microns; search radius: 1 micron; max frame gap: 3 frames; splitting/merging: FALSE; “Number of spots in track” >= 5.9; “Linearity of forward progression” of >=0.49; “Track max speed” of <= 1 micron/second; “Track stop” to be below the final time interval; “Track start” to be above the first time interval) then the Tracks.csv file is exported for analysis. Statistical analysis was done using an unpaired t-test if data were normally distributed or Kolmogorov–Smirnov test if data were not normally distributed. Data normality were determined using Q-Q plots generated in PRISM.

### MAP2 CRISPRi

CRISPRi sgRNA guides were designed using the online Genetic Perturbation Platform CRISPick tool created and maintained by the Broad Institute. The CRISPick parameters used were Reference Genome: Human GRCh38 (NCBI RefSeq v.GCF_000001405.40-RS_2025_08), Mechanism: CRISPRi, Enzyme SpyoCas9 (NGG), On Target Scorer: RS3i-Chen2013, Target(s): (Quick gene lookup enabled) MAP2, Library Mode: # No-Site Controls = 10 # Intergenic Controls = 10, CRISPick Quota: 10. The top 3 MAP2 targeted, or no-site targeted for control, sgRNA designs were put through cloning and validation by ICC. To express the MAP2 CRISPRi sgRNA constructs, Gibson Assembly primers matching both the sgRNA and restriction enzyme cut site upstream of the IRES locus in a pCig2 vector backbone. To design the Gibson Assembly primers the online tool NEBuilder was used. The sgRNAs were ligated into a pCig2 vector backbone using a kit (NEBuilder Gibson Assembly Kit; NEB; Cat# E2621S). The pCig2 vector used harbors an H2B-mCherry downstream of the IRES locus resulting in a final pCig2 based plasmid with the expression structure of sgRNA-IRES-H2B-mCherry. To validate the reduction of MAP2 in targeted sgRNAs and the lack of phenotype in no-site targeted sgRNAs, ICC was employed and a significant decrease was determined by using the H2B-mCherry to trace the soma of cells and a Student’s t-test of the delta between no-target control and MAP2 targeted sgRNAs with an alpha of 0.05.

### In utero electroporation

In utero electroporations were performed on E15.5 embryos of timed-pregnant mice, as previously described in Franco et. al., 2012 and Gil-Sanz 2013. Endotoxin free plasmid DNA was prepared with 0.1% fast green dye to a final concentration of 1 µg / µl in TE buffer (10 mM Tris base and 1 mM EDTA, pH 8.0). Plasmid DNA was injected into the lateral ventricles of the exposed embryos and electroporated with 5 pulses at 45 V for 80 ms pulses each, separated by 950 ms. All embryos developed to E18.5 or P10, then brains were dissected and fixed overnight at 4°C in 4% paraformaldehyde (PFA). A vibrating microtome (VT1200S; Leica, Buffalo Grove, IL) was used to cut 100 µm thick coronal sections. Sections were mounted on glass slides, then imaged on a spinning disk confocal microscope with a 20x objective for whole brain overviews and a 40x silicon immersion objective for regional imaging such as cortex, medial corpus callosum, and distal corpus callosum. Analysis includes at least three animals, both male and female, per timepoint, per condition. Sections were imaged on an Andor BC43 Benchtop Spinning Disk Confocal system. Z-stacks were acquired at 0.5 micron intervals for 31 microns or 3 microns depending on if the image were quantified for GFP+ cell distribution or visualization of whole slice sections, respectively.

### Statistical analysis

Data normality was assessed using PRISM normality tests, including Q-Q plots. If any group in a comparison were not normally distributed, then a Kolmogorov–Smirnov test was applied. If all groups compared were normally distributed, then an unpaired Student’s t-test was applied. An alpha of 0.05 was considered significant. Figure 2C-F, H-I; Figure 5G; Figure 6G use Kolmogorov-Smirnov t-tests while all other analyses apply an unpaired Student’s t-test.

## Supporting information

Supplemental Movie 1. GFP-MACF18 comets in a neuron expressing TUBA1A-WT. Scale bar is 10 microns.

Supplemental Movie 2. GFP-MACF18 comets in a neuron expressing TUBA1A-E254A. Scale bar is 10 microns.

Supplemental Movie 3. GFP-MACF18 pseudocolored green and SPY555 pseudocolored magenta in a neuron expressing TUBA1A-WT. Scale bar is 10 microns.

Supplemental Movie 4. GFP-MACF18 pseudocolored green and SPY555 pseudocolored magenta in a neuron expressing TUBA1A-E254A. Scale bar is 10 microns.

## SUPPLEMENTAL MATERIAL

**Supplemental Figure 1.**
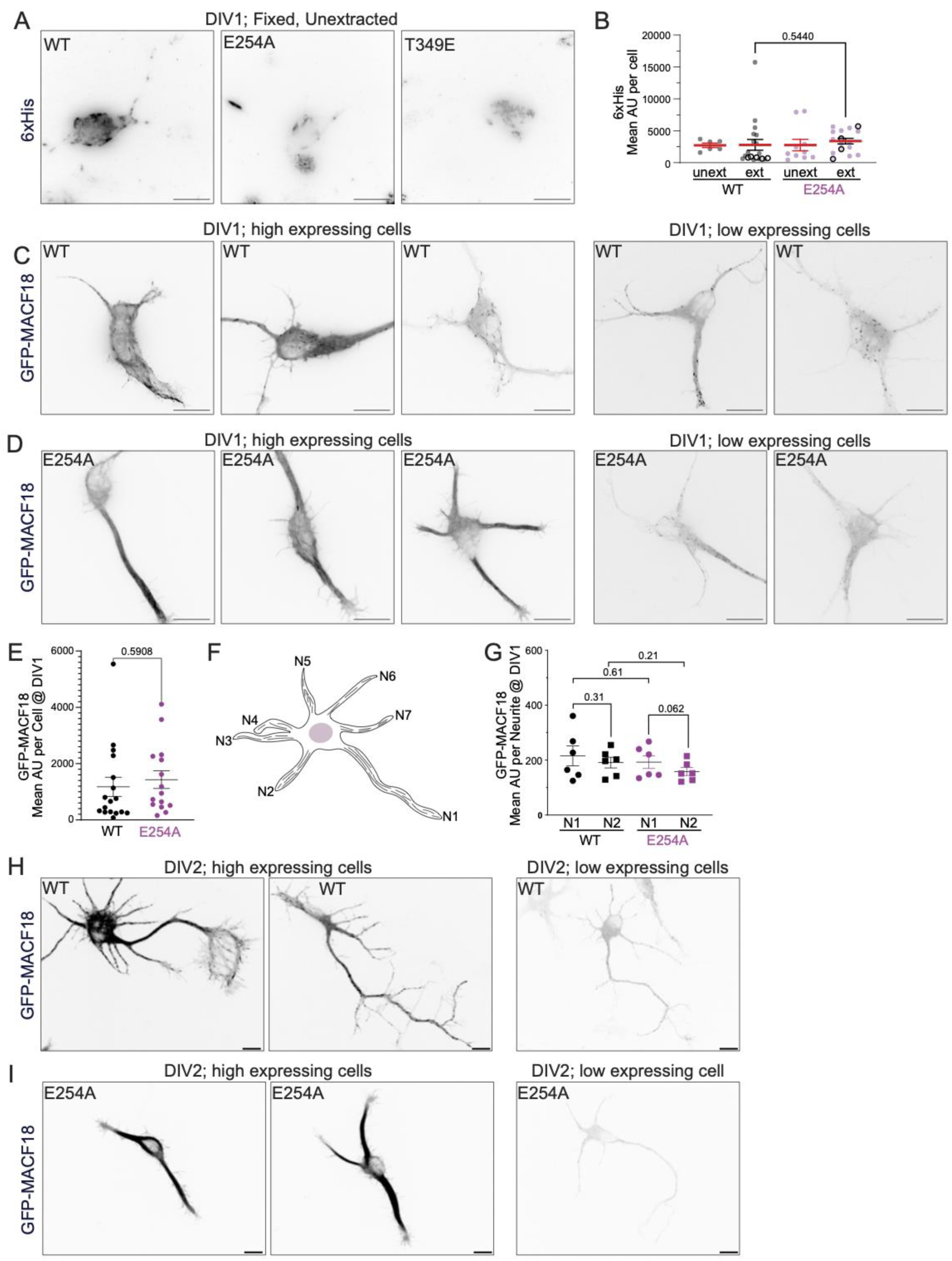
α-tubulin 6xHis and GFP-MACF18 imaging data. A) Immunocytochemistry staining for 6xHis in DIV1 primary rat neurons expressing TUBA1A-WT, TUBA1A-E254A, or TUBA1A-T349E. Samples were not extracted. All scale bars represent 10 microns. B) Mean intensity value of 6xHis signal observed in the whole cell in unextracted or extracted conditions. Strokes indicate biological replicates. Bars are mean values for all data points ± SEM. p-value determined by Student’s t-test. C) Living neurons co-expressing GFP-MACF18 and TUBA1A-WT at DIV1. Images represent high, medium, or low expressers determined by whole cell mean GFP-MACF18 intensity. D) Living neurons co-expressing GFP-MACF18 and TUBA1A-E254A at DIV1. Images represent high, medium, or low expressers determined by whole cell mean GFP-MACF18 intensity. E) GFP-MACF18 mean AU in the whole cell of neurons co-expressing GFP-MACF18 and either TUBA1A-WT or TUBA1A-E254A at DIV1 in live cells. F) Cartoon depiction of neurite numbering schema. G) GFP-MACF18 mean AU per neurite 1 and neurite 2 in cells co-expressing GFP-MACF18 and either TUBA1A-WT or TUBA1A-E254A at DIV1 in live cells. H) Living neurons co-expressing GFP-MACF18 and TUBA1A-WT at DIV2. Images represent high or low expressers determined by whole cell mean GFP-MACF18 intensity. I) Living neurons co-expressing GFP-MACF18 and TUBA1A-E254A at DIV2. Images represent high or low expressers determined by whole cell mean GFP-MACF18 intensity.

**Supplemental Figure 2.**
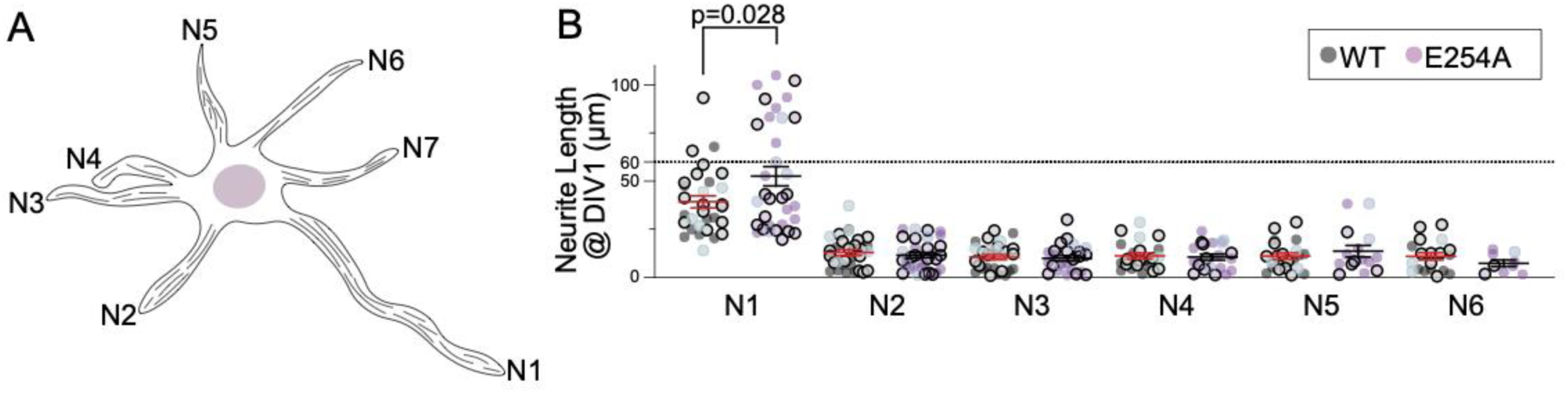
Neurite length data in DIV1 cells. A) Cartoon depiction of the neurite numbering schema starting with N1 as the longest neurite and incrementing to the next neurite clockwise. B) Neurite lengths of the first six neurites in neurons at DIV1 with a dotted line at 60 microns.

**Supplemental Figure 3.**
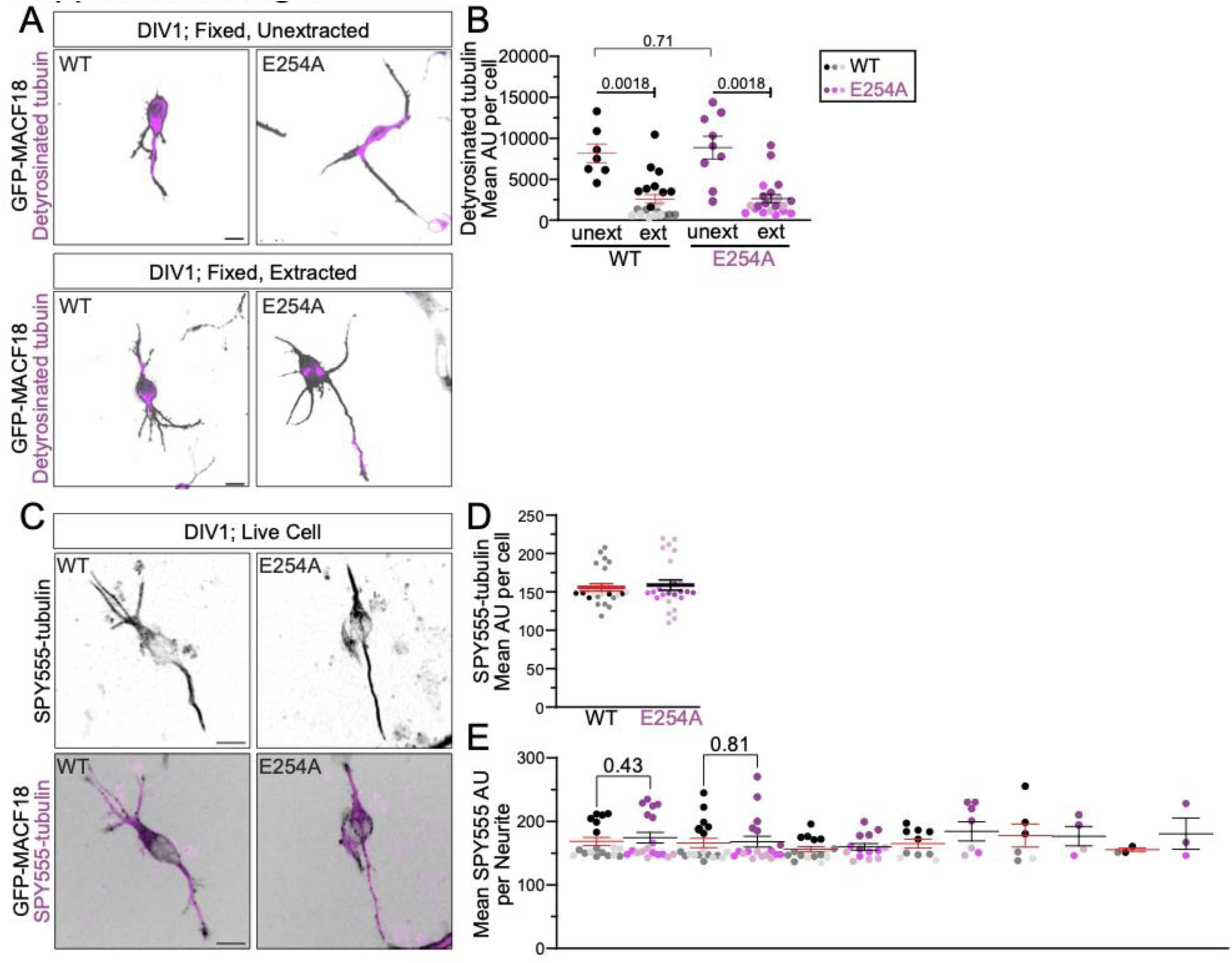
Detyrosinated tubulin and SPY555-tubulin imaging data. A) Unextracted or extracted, fixed neurons co-expressing GFP-MACF18 with either TUBA1A-WT or TUBA1A-E254A and stained for detyrosinated tubulin. Images show cells at DIV1. All scale bars represent 10 microns. B) Mean intensity value of detyrosinated tubulin signal observed in the whole cell in unextracted or extracted conditions. Shading indicates biological replicates. Bars are mean values for all data points ± SEM. p-value determined by Student’s t-test. C) Neurons co-expressing GFP-MACF18 with either TUBA1A-WT or TUBA1A-E254A and dyed with SPY555-tubulin. Images show live cells at DIV1. All scale bars represent 10 microns. D) Mean intensity value of SPY555-tubulin signal observed in the whole live cells. Shading indicates biological replicates. Bars are mean values for all data points ± SEM. p-value determined by Student’s t-test. E) Neurite intensity values of SPY555-tubulin signal observed in the whole live cells. Shading indicates biological replicates. Bars are mean values for all data points ± SEM. p-value determined by Student’s t-test.

**Supplemental Figure 4.**
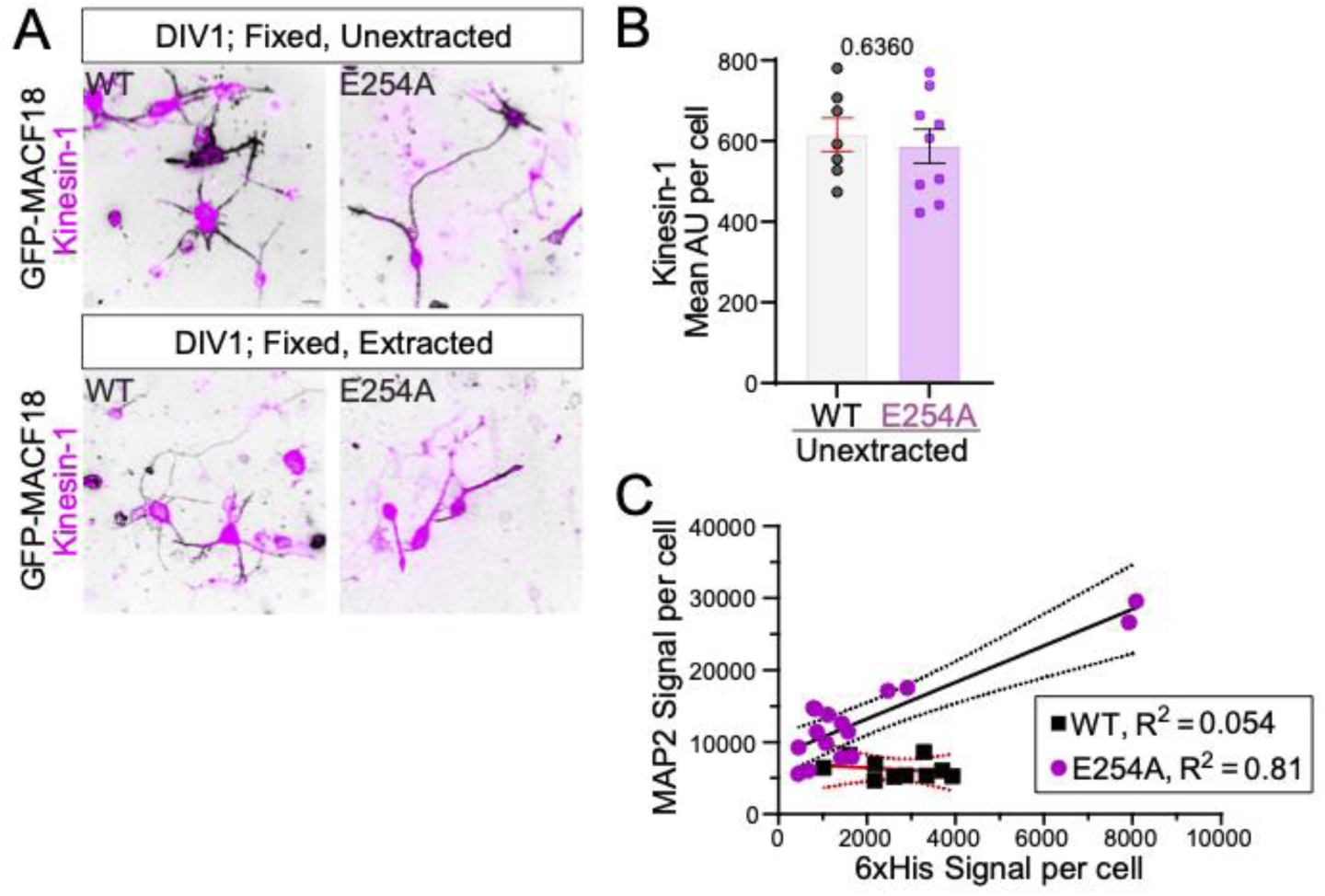
Kinesin-1 and MAP2A/B imaging data. A) Unextracted or extracted, fixed neurons co-expressing GFP-MACF18 with either TUBA1A-WT or TUBA1A-E254A and stained for Kinesin-1. Images show cells at DIV1. All scale bars represent 10 microns. B) Mean intensity value of detyrosinated tubulin signal observed in the whole cell in unextracted condition. Shading indicates biological replicates. Bars are mean values for all data points ± SEM. p-value determined by Student’s t-test. C) Correlation using linear regression between 6xHis signal and MAP2 signal in fixed unextracted neurons co-expressing GFP-MACF18 with either TUBA1A-WT or TUBA1A-E254A and stained for MAP2. Correlation 95% CI represented with dotted lines. Supplemental Movie 1. GFP-MACF18 comets in a neuron expressing TUBA1A-WT. Scale bar is 10 microns. Supplemental Movie 2. GFP-MACF18 comets in a neuron expressing TUBA1A-E254A. Scale bar is 10 microns. Supplemental Movie 3. GFP-MACF18 pseudocolored green and SPY555 pseudocolored magenta in a neuron expressing TUBA1A-WT. Scale bar is 10 microns. Supplemental Movie 4. GFP-MACF18 pseudocolored green and SPY555 pseudocolored magenta in a neuron expressing TUBA1A-E254A. Scale bar is 10 microns.

**Table S1.** DNA Plasmids used in this study.

| Plasmid # | Name |
|---|---|
| pJM548 | pCIG2-TUBA1A(WT)-int-6xHis-IRES-GFP |
| pJM602 | pCIG2-TUBA1A(E254A)-int-6xHis-IRES-GFP |
| pJM974 | pCIG2-TUBA1A(WT)-int-6xHis-IRES-GFP-MACF18 |
| pJM975 | pCIG2-TUBA1A(E254A)-int-6xHis-IRES-GFP-MACF18 |
| pJM1047 | pCIG2-IRES-CAMSAP2-MBD-pSuperTagRFP |
| pJM1081 | CRISPRi-H2B-mCherry-MAP2-Sg3 |
| pJM1082 | CRISPRi-H2B-mCherry-NoTargetControl |

**Table S2.**
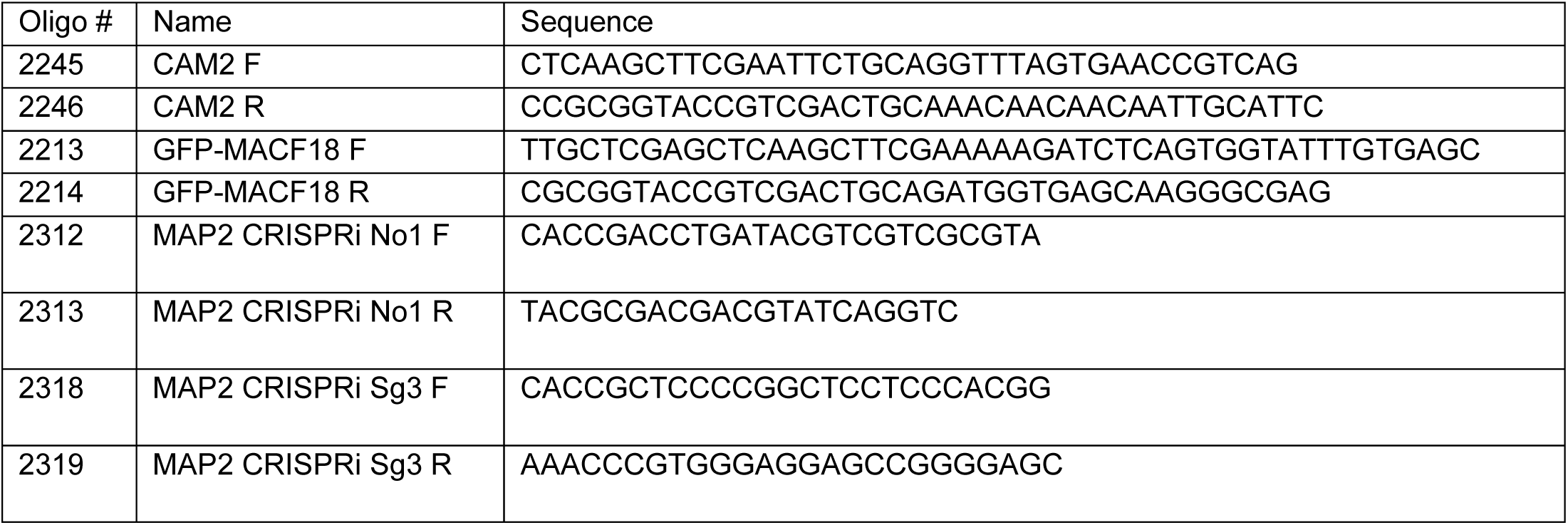
Oligonucleotides used in this study.

## Notes

### Competing Interest Statement

The authors have declared no competing interest.

### Funding

- National Institute of General Medical Sciences: R01GM166656, T32GM141742-04S1

