## Supplementary figures and images for "Microtubule lattice conformation promotes molecular and morphological neuron polarization"

### Supplemental Movie 3. GFP-MACF18 pseudocolored green and SPY555 pseudocolored magenta in a neuron expressing TUBA1A-WT. Scale bar is 10 microns.

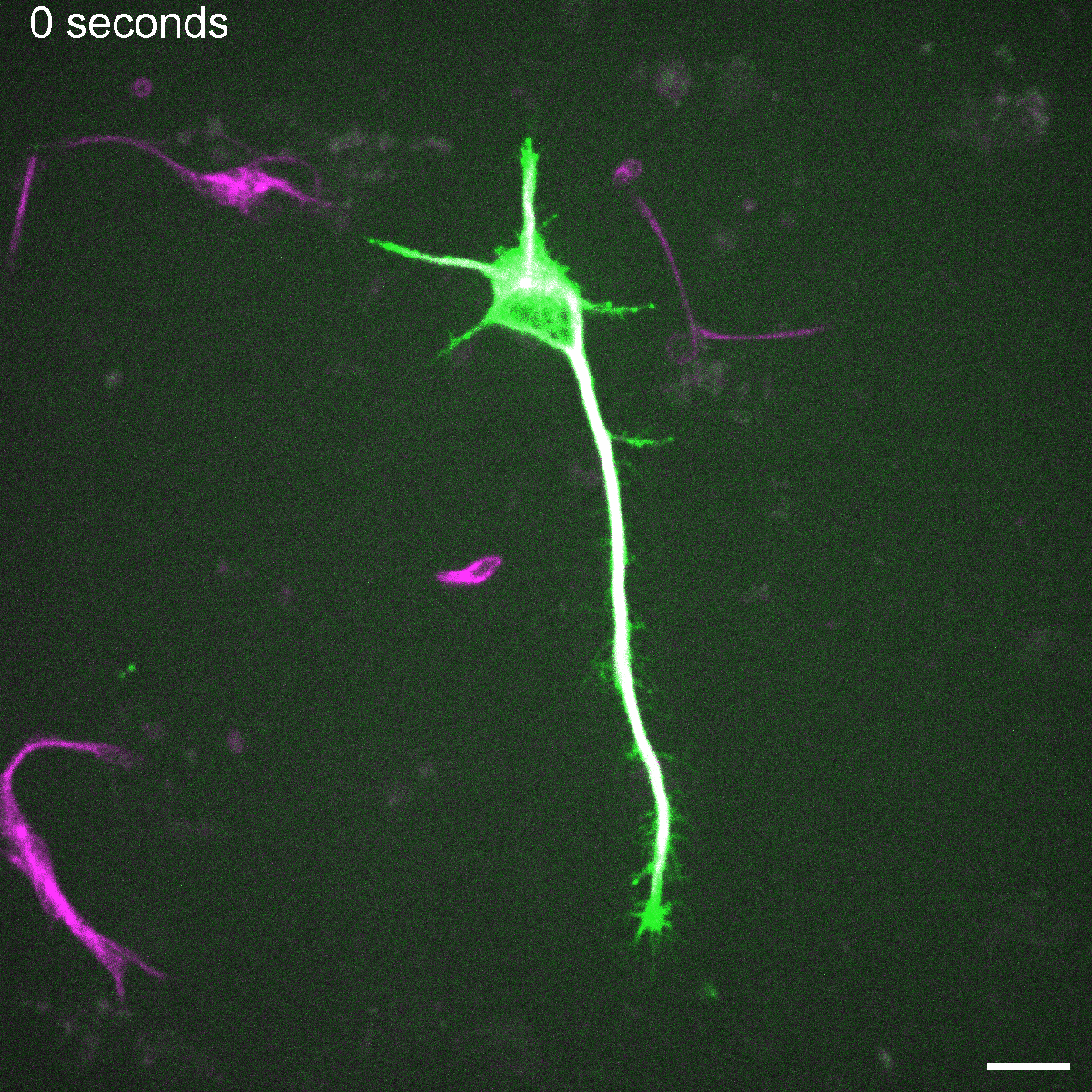

### Supplemental Movie 4. GFP-MACF18 pseudocolored green and SPY555 pseudocolored magenta in a neuron expressing TUBA1A-E254A. Scale bar is 10 microns.

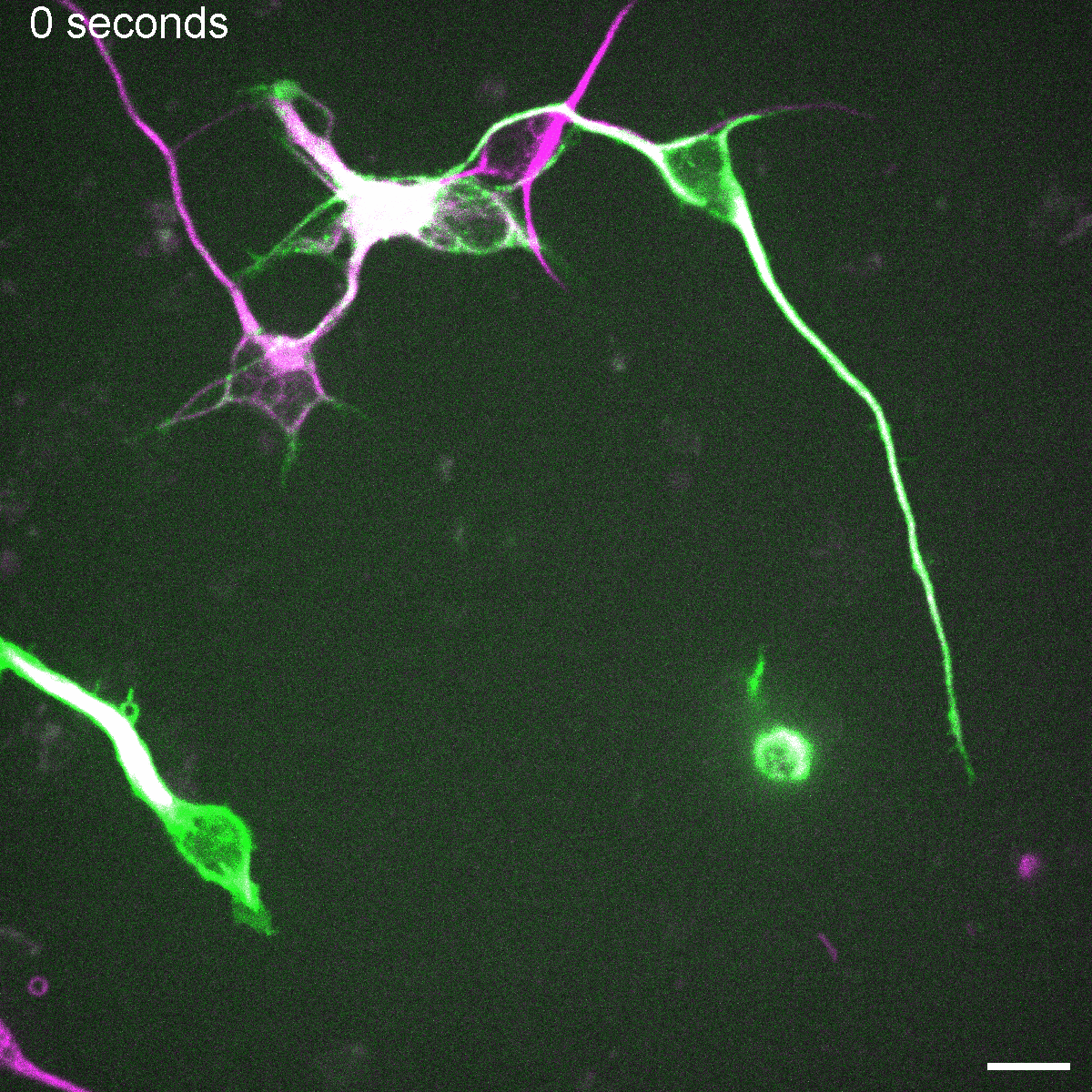
